# An integrated micro-CT and genotyping workflow for analysis of embryonic development in a non-model vertebrate

**DOI:** 10.64898/2026.12.14.774004

**Authors:** Tijana Vučić, Ilias Kotoulas, Ana Ivanović, Milena Cvijanović, Maja Ajduković, Bertie Joan van Heuven, Rob Langelaan, Dirk van der Marel, Ben Wielstra

**Affiliations:** Leiden University, Institute of Biology, 2333BE Leiden, The Netherlands; Naturalis Biodiversity Center, 2333CR Leiden, The Netherlands; University of Belgrade, Faculty of Biology, Institute of Zoology, 11000 Belgrade, Serbia; University of Antwerp, Functional Morphology Research Group, 2610 Antwerp, Belgium; University of Belgrade, Institute for Biological Research „Siniša Stanković”, National Institute of the Republic of Serbia, Department of Evolutionary Biology, 11000 Belgrade, Serbia

**Keywords:** amphibians, balanced lethal system, deep learning segmentation, embryology, 3D histology, 3D modelling, *Triturus*

## Abstract

We optimize a large-scale screening micro-CT workflow for 3D reconstructions of embryos, followed by genotyping, enabling continuous visualization of internal and external morphology, from cleavage to the final phase of embryonic development. This workflow is tested for over 500 embryos of *Triturus* newts, a genus characterized by a balanced lethal system that causes mortality of 50% of embryos. For a subset of embryos, we assessed the suitability of 3D surface models for geometric morphometric analyses of developmental anomalies in two separate tests: first, by examining size and shape variation across genotypes and embryonic stages, and second, by comparing models generated through manual and AI-based segmentation.

The results were largely dependent on embryonic developmental stage. Genotyping from nuclear DNA provides reliable results from gastrulation onwards. During cleavage, gastrulation, and neurulation, virtual sections enable the tracking of key developmental features such as cell proliferation, blastocoel formation, and germ layer differentiation. From the mid-tailbud stage onward, development can be followed internally and externally. Obtained 3D models during the tailbud phase are suitable for downstream geometric morphometric analyses. No statistically significant differences in size or shape were detected between models generated using manual and AI-based segmentation.

Our approach facilitates integrative 3D visualization and molecular identification of individual embryos across embryonic phases. This workflow can be used for research in evolutionary developmental biology, including morphological variation and developmental abnormalities, as well as the genotype-phenotype relationships underlying them, especially in non-model systems.

## 1. Introduction

Embryonic development is a fascinating process, involving cell division and differentiation, through which a complex multicellular organism emerges from a single fertilised egg cell (Gilbert, 2010). Recent technological and methodological advances in tracking developing embryos provide new insights into embryogenesis (Wang et al., 2025). Among the rapidly evolving approaches, various 3D volumetric imaging techniques stand out as powerful tools for digitally visualising and analysing the intricate process of embryonic development (Metscher, 2009, 2011; Hsu et al., 2016; Keklikoglou et al., 2021).

Micro-CT is a non-destructive imaging technique that produces high-resolution, automatically aligned, and calibrated volumetric images. It allows for detailed visualisation of both external morphology and internal anatomy of tissues and organs, employing contrast-enhancing staining agents based on heavy metals, such as iodine or phosphotungstic acid (PTA) to enable detailed tissue differentiation (Metscher, 2009, 2011; Descamps et al., 2014; Gignac and Kley, 2014; Gignac et al., 2016; du Plessis et al., 2017; Lesciotto et al., 2020). The rapid development of machine learning methods has introduced a new perspective on the use of 3D imaging by incorporating artificial intelligence (AI) neural networks, which automatically enhance tomographic images and improve tissue structure clarity. This approach substantially reduces the time required for segmentation and 3D model reconstruction, while also decreasing researcher effort and the potential for human bias (e.g. Suzuki, 2017; Ertürk, 2024; Islam et al., 2024).

There are many practical advantages to using 3D imaging in embryonic developmental studies. Traditional histology, which enables exploration of tissues at the cellular level, relies on physical sectioning and provides very detailed and useful, but partial context in two dimensions. Scanning the whole embryo enables its virtual dissection and therefore 3D histological and histopathological analyses. The benefits of 3D histological imaging are that it preserves the integrity of tissue architecture, enables the exploration of anatomical features from any angle and allows the extraction of quantitative data for further analyses (i.e. volumetry, geometric morphometrics). This is particularly valuable in developmental biology, where precise spatial context is critical to understand organogenesis and identify structural malformations (Senter-Zapata et al., 2016; Pichat et al., 2018; Maes et al., 2025).

Another advantage of 3D imaging is that it can be used as a primary phenotypic screening method, enabling rapid, high-throughput screening of whole embryos, making it especially useful for studies involving mutant lines (Wong et al., 2012). Mutations in a single gene can lead to abnormalities across multiple organs, which may be overlooked when examining only individual tissues or using 2D histological sections, while 3D imaging allows efficient detection of structural abnormalities and their association with specific genotypes. This approach is well-established in mouse embryo phenotyping, where 3D imaging is used to assess morphological changes in tissues and organs (Wong et al., 2012; Dickinson et al., 2016; Handschuh and Glösmann, 2022).

Despite 3D imaging offering many advantages, its application in studies on embryonic development has mostly been restricted to well-established model organisms, where genetic tools and standardised staging systems are readily available. The balanced lethal system in *Triturus* newts provides a naturally occurring model for investigating genotype-associated developmental abnormalities during embryonic development without the need for experimental genetic manipulation. This system involves two non-recombining variants of chromosome 1 (1A and 1B), each carrying unique lethal recessive mutations. Heterozygous individuals (1A1B=1B1A) survive, whereas all homozygotes (1A1A and 1B1B) die during embryogenesis (Horner and Macgregor, 1985; Sessions et al., 1988; Wielstra, 2020; de Visser et al., 2025; France et al., 2025; Paulouskaya et al., 2026). Before perishing, homozygotes express delayed development and exhibit anatomical and morphological abnormalities that are most pronounced in the head and tail regions (Horner and Macgregor, 1985; Sessions et al., 1988). This makes the embryonic development of *Triturus* a promising system for integrating 3D morphological analysis with genotypic profiling, providing unique insights into genotype–phenotype relationships.

Here, we present a methodological pipeline that combines high-resolution 3D imaging across embryonic stages with a protocol for fast and reliable genotyping (1A1A vs. 1A1B vs. 1B1B; Meilink et al., 2025). For embryo fixation, staining, and scanning, we optimise a protocol for scanning mice embryos, developed to limit shrinkage artefacts and increase tissue-layer contrast, while maintaining nucleic acid integrity (Green et al., 2017). We describe each step in detail, from embryo fixation to a deep learning-based reconstruction of high-resolution 3D models, while addressing the major challenges involved. The main aim of our protocol is to efficiently screen a large number of embryos, covering all phases of embryonic development, from zygote to hatchling, to obtain multiple specimens per embryonic stage and per genotype for downstream analyses. Accordingly, we address specific questions in this study: (1) whether embryos can be successfully genotyped after micro-CT scanning with iodine-based staining across embryonic development; (2) whether micro-CT imaging provides sufficient-quality data to resolve internal embryonic anatomy (checked on whole sample of 514 scanned embryos); (3) whether these data can be used to generate reliable 3D external surface models (subset of embryos, in total 67 3D surface models); (4) whether the resulting models are suitable for geometric morphometric analyses of embryo size and shape (25 embryos), and (5) whether models derived from manual and AI-based segmentation produce comparable estimates of embryonic size and shape (21 embryos, 42 3D models).

## 2. Material and methods

### 2.1. Sample collection

*Triturus ivanbureschi* embryos were obtained at different ontogenetic stages, ranging from zygote to the prehatching phase (Table 1), at the University of Belgrade, Serbia, over the period 2022-2025, under constant experimental conditions described in detail in Vučić et al. (2024). Adult animals used to produce the embryos originated from two populations: Zli Dol, Serbia (permit no. 353-01-75/2014-08 of the Ministry of Energy, Development and Environmental Protection of the Republic of Serbia) and Brebevnica, Serbia (permit no. 353-01-1506/2022-04 of the Ministry of Environmental Protection of the Republic of Serbia). The experimental procedures were approved by the Ethics Committee of the Institute for Biological Research “Siniša Stanković,” University of Belgrade (decisions no. 03-03/16 and 01-1949). Experiments were performed in accordance with the Directive 2010/63/EU.

**Table 1.**
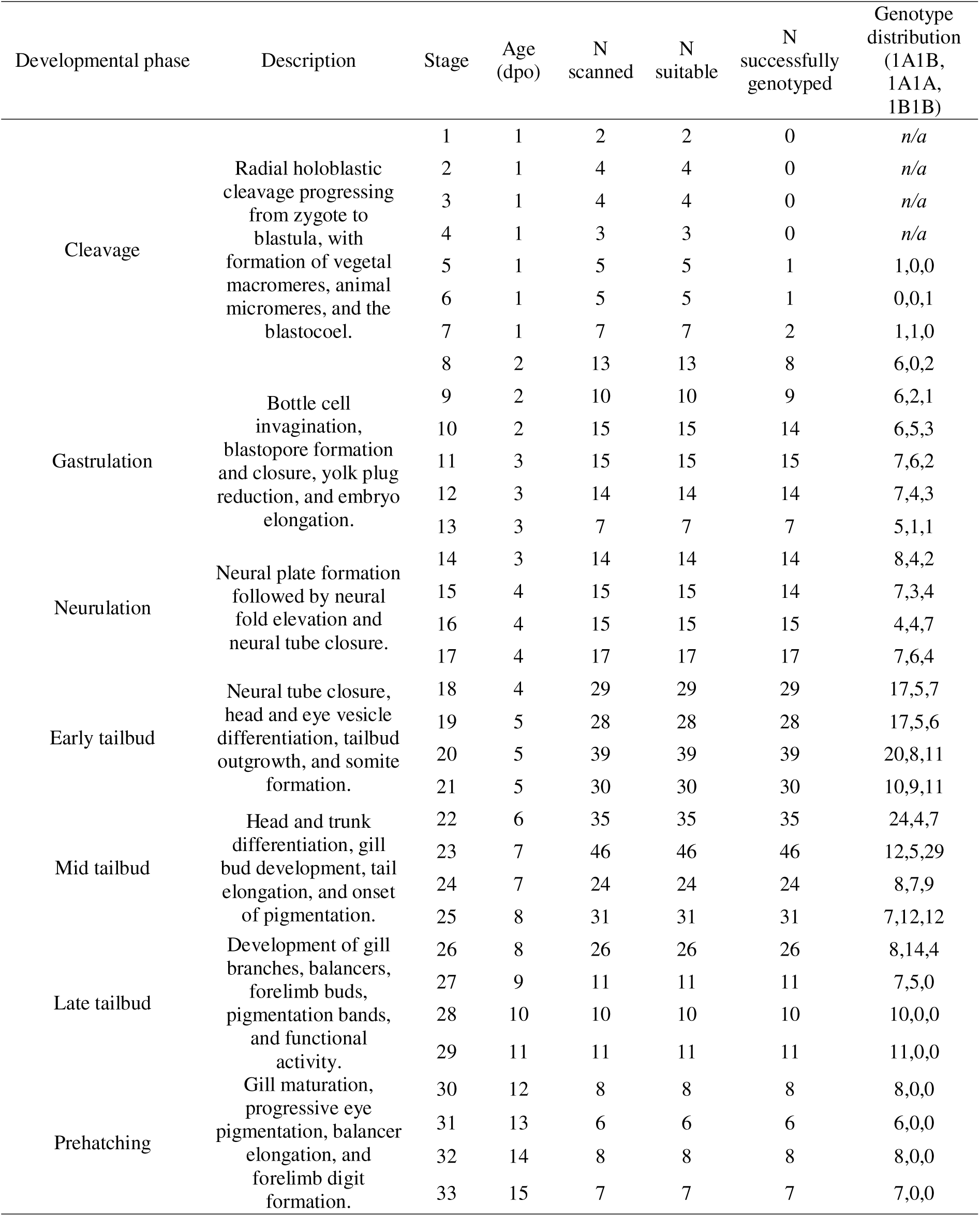
Summary of the analysed embryonic developmental phases, corresponding embryonic stages, and genotyping results. Each developmental phase is described by its major external morphological characteristics, the embryonic stages it encompasses, and the corresponding mean age (days post-oviposition – dpo), following Vučić et al. (2024). For each stage, the number of embryos scanned (N scanned), the number suitable for internal anatomy analyses (N suitable)*, the number successfully genotyped (N successfully genotyped), and the genotype distribution (heterozygote – 1A1B; homozygotes – 1A1A, 1B1B) among successfully genotyped embryos are presented. *n/a* indicates that no embryos were successfully genotyped for that stage. *Please note that suitability for internal anatomy analyses does not necessarily indicate preservation of external morphology sufficient for accurate 3D surface reconstruction.

*Triturus* newts lay relatively large eggs, one by one, and provide additional protection by wrapping the eggs in leaves of underwater vegetation (Miuad, 1994). Instead of vegetation we provided transparent plastic strips which facilitated the detection of newly laid eggs. After eggs were laid, they were transferred in Petri dishes filled with dechlorinated tap water (changed every second day) and kept at a constant air temperature (19 °C). Embryos were checked daily. At specific embryonic stages, embryos were photographed with a Nikon Digital Sight Fi2 Camera (2017) attached to Nikon SMZ800 stereo zoom microscope (Nikon Instruments Inc., NY, USA) in at least three views (ventral, dorsal and lateral). Upon photographing, each embryo was collected separately and labelled with a unique ID, so photographs could be later connected to the scanning and genotyping data.

### 2.2. Sample preparation and scanning

We optimized the protocol by Green et al. (2017) for micro-CT scanning in mice embryos, based on the PAXgene Tissue System (Qiagen, PreAnalytics, Cat. Nos. 765312 and 765512). The PAXgene Tissue System is primarily used in human pathology and enables the preservation of both tissue morphology and biomolecules (Gündisch et al., 2013; Mathieson et al., 2016). Embryos were fixed in PAXgene Tissue Fixative. To check how long tissue fixative needed to penetrate into embryonic tissues to give satisfactory imaging and genotyping results, we explored three different fixation durations, where embryos were kept in tissue fixative for: 1) 48 hours spinning on a rotator at room temperature and an additional 24 hours without a rotator, 2) 24 hours spinning on a rotator and an additional 24 hours at room temperature, and 3) 72 hours at room temperature without a rotator. After fixation, embryos were rinsed three times for 20 minutes in PAXgene Tissue Stabiliser with 96% ethanol (tissue stabiliser in further text) and stored at -20°C freezer in 2ml Eppendorf tubes filled with stabiliser. Embryos were shipped to Naturalis Biodiversity Center, Leiden, The Netherlands, on dry ice, where they were kept at -20°C until further processing.

Staining and scanning of embryos was done at Naturalis Biodiversity Center. For staining, we tried an iodine-based staining solution (1% weight-to-volume iodine dissolved in stabiliser at least overnight on a rotating platform) and 1% phosphotungstic acid (PTA) in 70% ethanol. Staining was done in 2ml Eppendorf tubes half-filled with staining solution. For iodine-based staining, fresh staining solution was made regularly. We tried several different durations of staining, from 18 hours on a rotator at room temperature to three days in total, of which at least three hours on a rotator at room temperature and the rest in a fridge at 4°C. The latter was used when embryos needed to be stained over the weekend. For PTA staining, embryos in the staining solution were left on a rotator for five consecutive days at room temperature and the rest of staining period was without rotator. We checked progress of staining every few weeks up to one year.

Upon staining, embryos were rinsed with stabiliser, placed in 10µl pipette tips filled with stabiliser, and closed with plasticine, before mounting them on the scanner holder. Scanning was done with a Zeiss Xradia 520 Versa 3D X-ray microscope (Carl Zeiss AG, Oberkochen, Germany). Settings depended on the age and size of embryos and were as follows: optical magnification 4x, voltage 60 kV/5W, exposure time 1.2-9 s (mostly 1.8-3 s), field of view 2800-4200 µm, pixel size 1.3-2.5 µm, images taken per scan 2001 to 2801 with angle range 180°+fan. All scanning data were reconstructed with Zeiss Scout&Scan and Zeiss Reconstructor software (both Carl Zeiss AG, Oberkochen, Germany) and saved as TIFF files. Obtained slices were visually checked with the ImageJ software (Rueden et al., 2017) to evaluate scanning data quality and determine whether the embryos were qualified for further processing and genotyping. After scanning, embryos were placed in fresh tissue stabiliser and stored at -20°C until genotyping.

### 2.3. Genotyping of individual embryos after scanning

Genotyping followed the protocol of Meilink et al. (2025). DNA was extracted from the scanned embryos using the Wizard Genomic DNA Purification Kit (Promega, Cat. No. A1120). A multiplex PCR was performed using the QIAGEN Multiplex PCR master mix (Qiagen, Cat. No. 206152) using three pairs of primers targeting three nuclear DNA markers: a marker on chromosome 1A (PLEKHM1, 336 bp), a marker on chromosome 1B (NAGLU, 416 bp) and a control marker positioned on a different chromosome and not associated with the balanced lethal system (CDK17, 537 bp). PCR conditions were: a hot start for 15 min at 95°C, 35 cycles of denaturation for 30 s at 95°C, annealing for 1 min at 56°C with extension for 1 min at 72°C, and 10 min final extension at 72°C. Genotypes were called based on agarose gel electrophoresis. 1A1B heterozygote embryos should exhibit three bands, corresponding to all three loci, 1A1A homozygous embryos two bands, corresponding to the (relatively short) PLEKHM1 and CDK17 loci, and 1B1B homozygous embryos two bands, corresponding to the (relatively long) NAGLU and CDK17 loci (Meilink et al., 2025). In total, 514 embryos across embryonic phases and stages were scanned and genotyped (Table 1).

### 2.4. 3D surface models of embryo shape

We generated 3D surface models of external morphology for a subset of embryos and conducted two analyses: (1) examining size and shape variation across genotypes and developmental stages, and (2) comparing models of the same individuals generated using manual and AI-based segmentation. For manual segmentation we used Avizo (Thermo Fisher Scientific, version 2020.3.1) and for segmentation with deep machine learning protocols we used Dragonfly (Comet Technologies Canada Inc., Montreal, Canada). In Avizo, we first used a median filter for the micro-CT images and filtered images were subsequently segmented using the watershed algorithm. In Dragonfly, AI segmentation with a median filter was applied.. The AI model was trained in the Deep Learning module, using micro-CT data of three embryos per stage, segmented in the Segmentation Wizard module. Manuals are available as Appendices 1 and 2.

#### 2.4.1. Comparing external morphology across genotypoes and embryonic stages

First, we tested whether the obtained 3D surface models could be used for analysing developmental anomalies and arrested growth by geometric morphometrics. We randomly selected 25 embryo models (two to three individuals per genotype; Supplementary Table S1) at three embryonic stages, encompassing the early (stage 20) and mid (stages 22 and 24) tailbud phases, during which developmental arrest is expected to coincide with changes in external morphology (D’Amen et al., 2006). We used the models reconstructed in Avizo software. The shape of the embryo was captured with 13 landmarks. Each landmark corresponded to anatomical points on structures that are observable and well-defined in all three embryonic stages. Placement of landmarks was based on somite position and conducted by locating these structures using the virtual slices representing internal anatomy in Avizo software (Figure 1; Supplementary Table S2).

**Figure 1.**
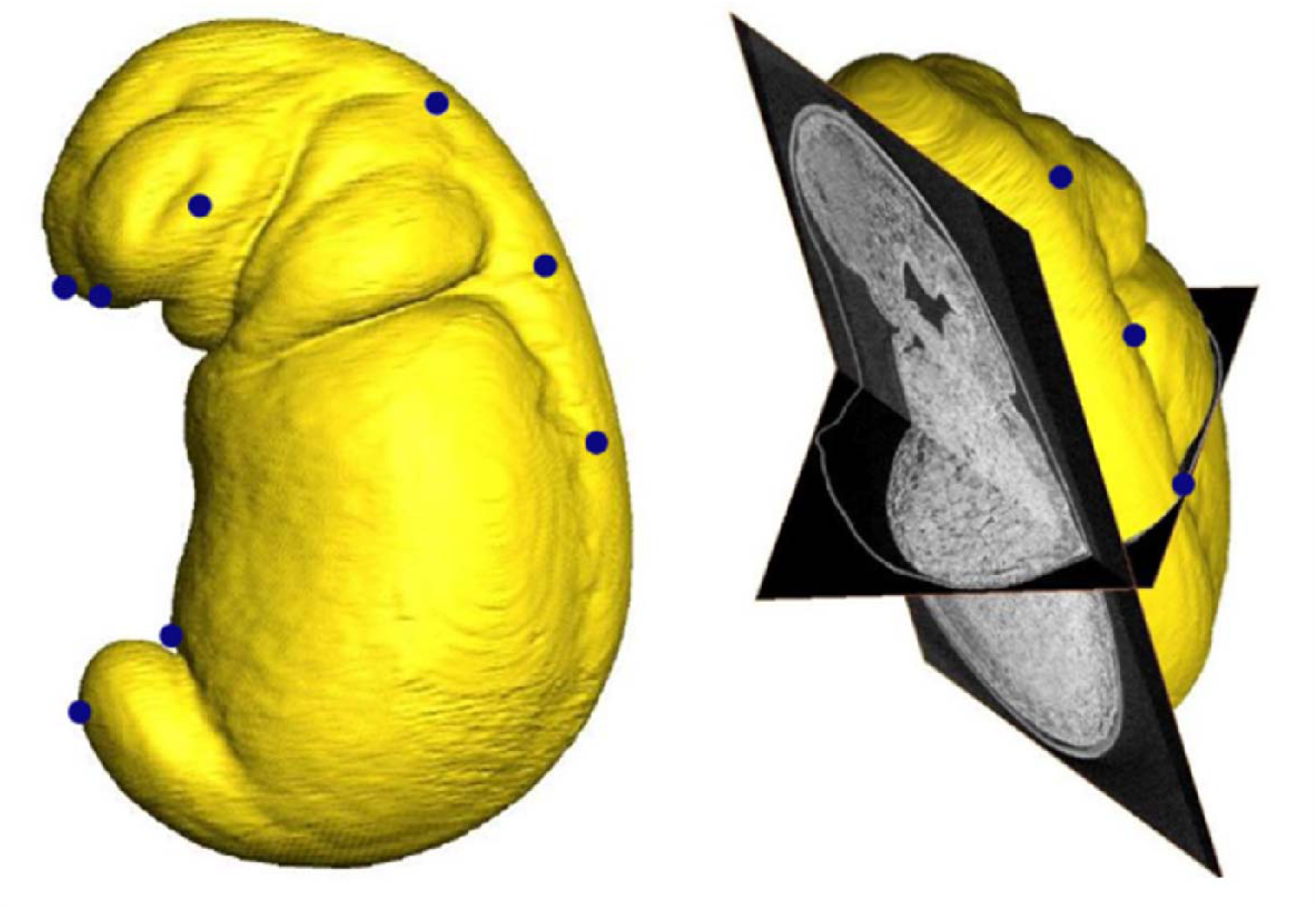
3D surface model of a *Triturus* embryo at stage 24 (mid tailbud phase), produced with Avizo software. The landmarks (blue dots) used to test utility of 3D surface models for geometric morphometric analyses are placed on the surface. Virtual slices were used to place landmarks on the dorsolateral external positions of the somites.

#### 2.4.2. Comparing 3D models obtained by manual- and AI-based segmentation

In the second test, we checked if there are size and shape differences between surface models obtained by the two different software and segmentation approaches by employing geometric morphometric analysis on the same 21 individuals (42 models in total, 21 produced in Avizo and 21 produced in Dragonfly). All embryos were heterozygous (i.e., 1A1B) to minimize potential errors due to differences between hetero- and homozygous individuals in the balanced lethal system, with several embryos per stage (stage 20 – 6 individuals, stage 22 – 8 individuals, stage 24 – 7 individuals). We used 9 landmarks (Supplementary Table S3) to capture embryo shape in 3D Slicer v.5.11.0 (Fedorov et al., 2012). Surface model reconstructions and landmarking for both tests were done by one person (I.K.).

#### 2.4.3 Statistical analyses

For both tests, geometric morphometric analyses were conducted in R (R Core Team, 2025) in the geomorph (Baken et al., 2021; Adams et al., 2025) and RRPP (Collyer and Adams, 2018, 2024) packages. A General Procrustes Analysis was conducted using the *gpagen* function to obtain shape variables (Procrustes coordinates). To test the utility of 3D surface models for geometric morphometric analyses we used a Procrustes ANOVA (*procD.lm* function), with a residual randomization permutation procedure (RRPP) with 999 permutations, and checked for differences in embryonic shape associated with genotype and embryonic stage. The model included genotype and embryonic stage as factors as well as their interaction. Additional stage-specific Procrustes ANOVAs were performed to assess genotype effects within each embryonic stage. For stages showing significant or marginal genotype effects, post-hoc pairwise comparisons among genotypes were conducted using permutation-based tests of least-squares mean shape differences (*pairwise* function).

To test for differences between models produced by different software and segmentation methods, we performed a Procrustes ANOVA using a RRPP with 999 permutations. The model included software and embryonic stage as fixed effects, and ID as a factor to account for repeated measurements of the same individual in both software packages. Inclusion of ID controlled for individual-specific shape variation and allowed a paired comparison between software-generated models. To visualize shape variation, we conducted Principal Component Analysis (PCA) with the *gm.prcomp* function.

## 3. Results

### 3.1. Staining and scanning

After 18 hours of staining, the iodine-based staining solution already penetrated the tissues sufficiently to provide good contrast. Staining performed at both room temperature and under cold temperature in refrigeration, yielded satisfactory results. In contrast to iodine, PTA required a prolonged time (in the order of months) to penetrate the protective layers, making it unsuitable for screening a large number of embryos. The scanning process for each embryo lasted approximately 4 to 5 hours, depending on embryo size and stage. Visual inspection confirmed that scans across all embryonic stages generally provided sufficient image quality for virtual sectioning and the assessment of internal anatomical features (Table 1), although the preservation of external morphology varied among specimens, mostly concerning embryos collected during the cleavage, gastrulation, neurulation and early tailbud phases.

### 3.2. Internal embryonic anatomy

The ectodermal layer appeared to be the most susceptible to damage (Figure 2), with the least visible damage observed in embryos fixed without rotation during a prolonged time (72h). Embryos from the cleavage, gastrulation, and neurulation phases (during first four to five days of development; Table 1) were particularly fragile, and well-preserved external morphology was obtained in only a limited number of specimens. Ectodermal tissue discontinuities and alterations to the external shape were common during these early stages. However, such damage did not preclude the visualization of internal anatomy. Virtual sections allowed us to follow developmental changes throughout embryogenesis, including cellular proliferation during cleavage and the formation of key structures during gastrulation and neurulation (Table 1, Figure 2). From the early tailbud phase onwards, reconstruction of the overall external morphology also became more feasible, with preservation improving substantially towards the mid- and late tailbud and prehatching stages (Table 1, Figure 3). Thus, although external morphology was not consistently preserved well enough for reliable 3D surface reconstruction, the internal anatomical information remained accessible across all embryonic stages.

**Figure 2.**
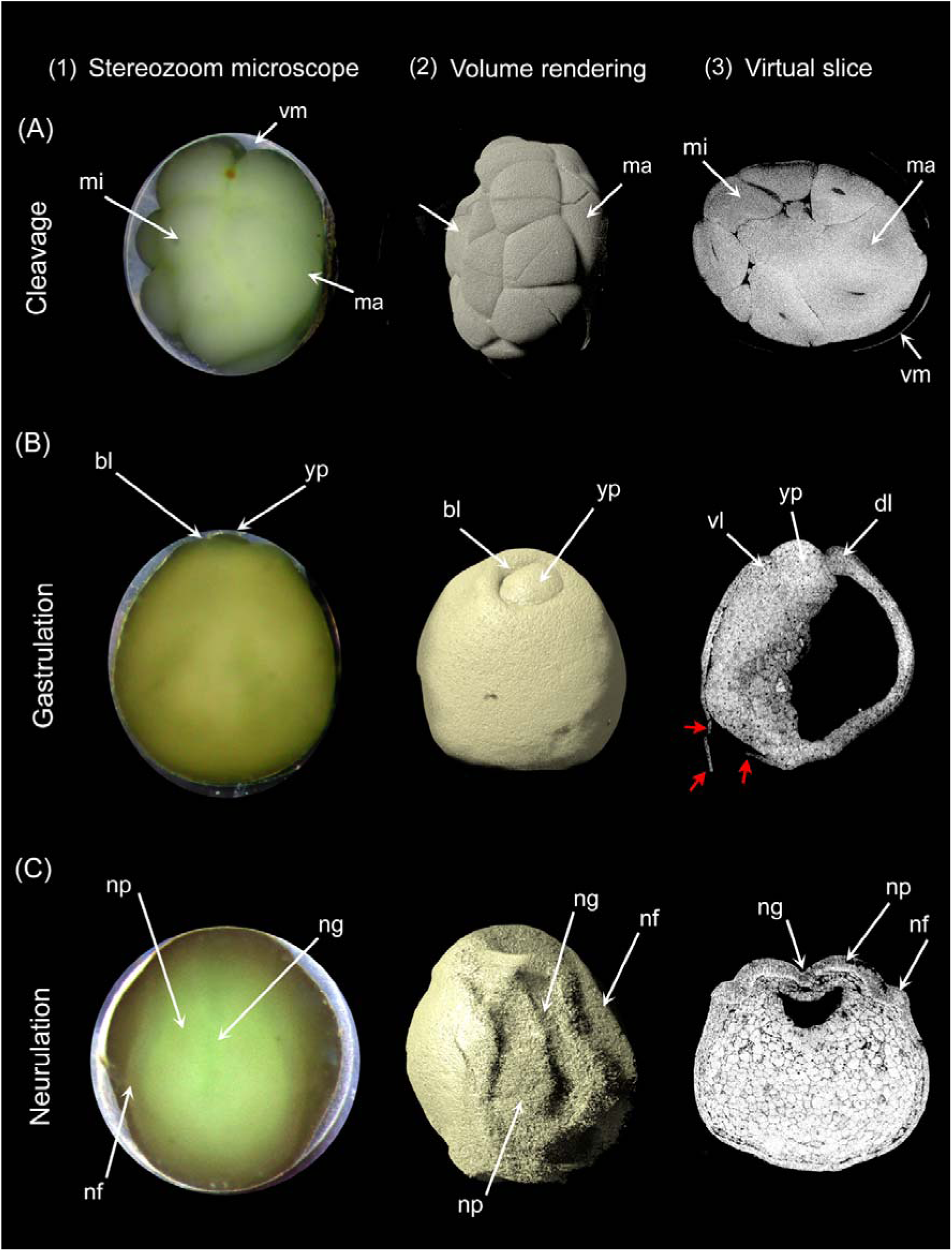
Representation of *Triturus ivanbureschi* embryonic development during the first four days by (1) stereozoom microscope images (20x magnification) before fixation, (2) 3D volume renderings and (3) 2D virtual sections at the middle slice. (A) Cleavage at embryonic stage 5. The embryo (ID – iva569) is one day old and has an unknown genotype. External diagnostic characters visible in the midline cross-section: ma – macromeres, mi – micromeres, vm – vitelline membrane. (B) Gastrulation at embryonic stage 12. The embryo (ID – iva391) is three days old and has a 1A1B genotype. External diagnostic characters visible in the midline longitudinal section: bl – blastopore, yp – yolk plug, vl – ventral blasotopore lip, dl – dorsal blastopore lip. (C) Neurulation at embryonic stage 15. The embryo (ID – iva745) is four days old and has a 1A1B genotype. External diagnostic characters visible in the midline cross-section: np – neural plate, nf – neural fold, ng – neural groove. Red arrows indicate breaks in the ectodermal layer, the most commonly observed artefact associated with sample fixation and/or scanning procedures.

**Figure 3.**
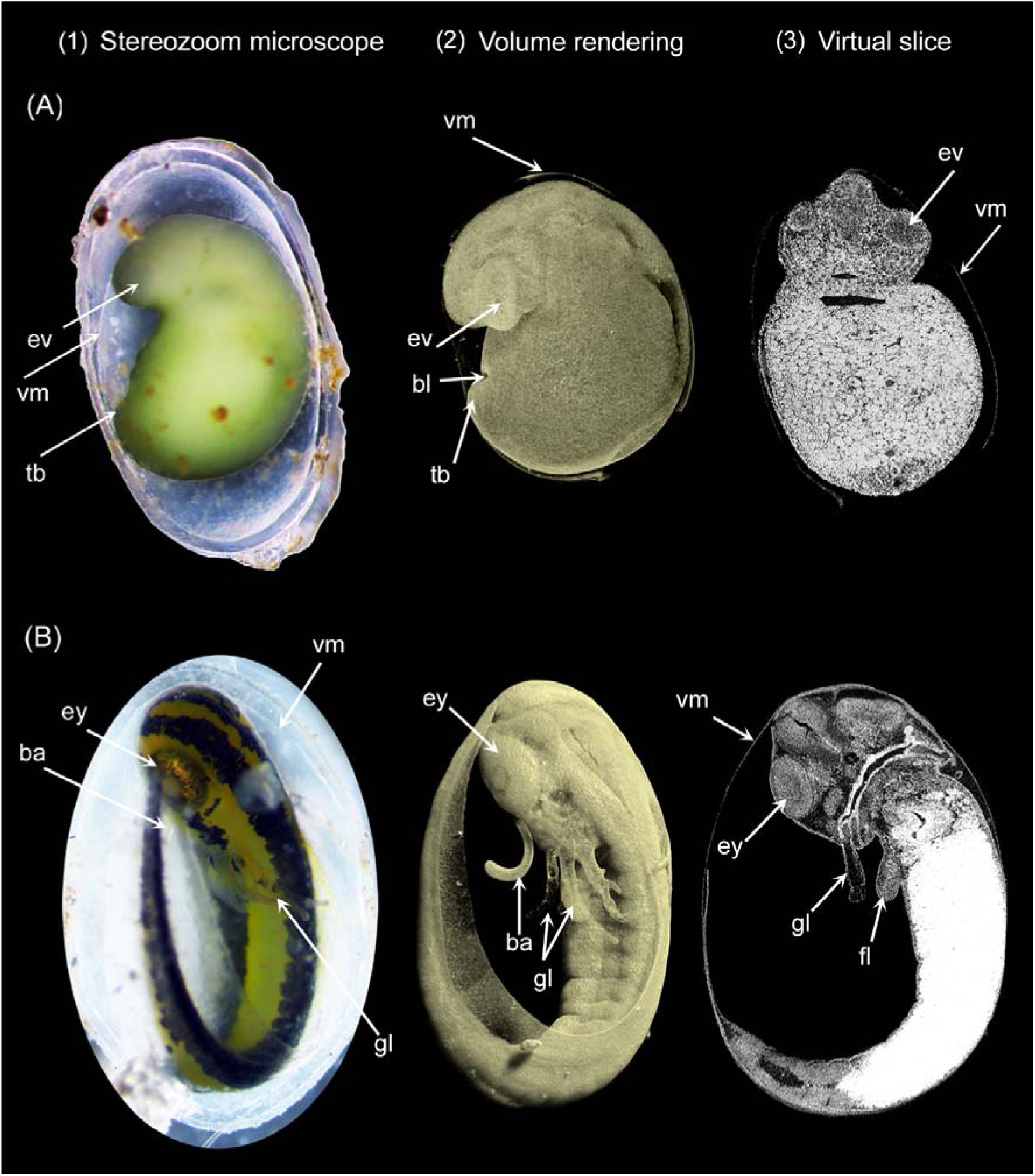
Representation of *Triturus ivanbureschi* embryonic development from the 5^th^ to 15^th^ day by (1) stereozoom microscope images (20x magnification) before fixation, (2) 3D volume renderings and (3) 2D virtual sections at the middle slice. (A) Mid tailbud phase at embryonic stage 22. The embryo (ID – iva237) is six days old and has a 1A1B genotype. External diagnostic characters visible in the midline longitudinal section: ev – eye vesicle, tb – tailbud, bl – blastopore, vm – vitelline membrane. (B) Prehatching phase at embryonic stage 33. The embryo (ID – iva097) is 15 days old and has a 1A1B genotype. External diagnostic characters visible in the midline longitudinal section: ey – eye, ba – balancer, gl – gills, fl – front limb, vm – vitelline membrane.

### 3.3. Genotyping

During the cleavage phase, genotyping could not be performed successfully at stages 1-4 and yielded unreliable results at stages 5-8 (Table 1), even after doubling the amount of DNA in the reaction mix (2 instead of 1 μL of DNA extraction). Beginning with gastrulation, the genotyping produced consistent and reliable results, even when embryos had been kept in the scanner at room temperature for an extended period, e.g. over the weekend (Table 1, Figure 4).

**Figure 4.**
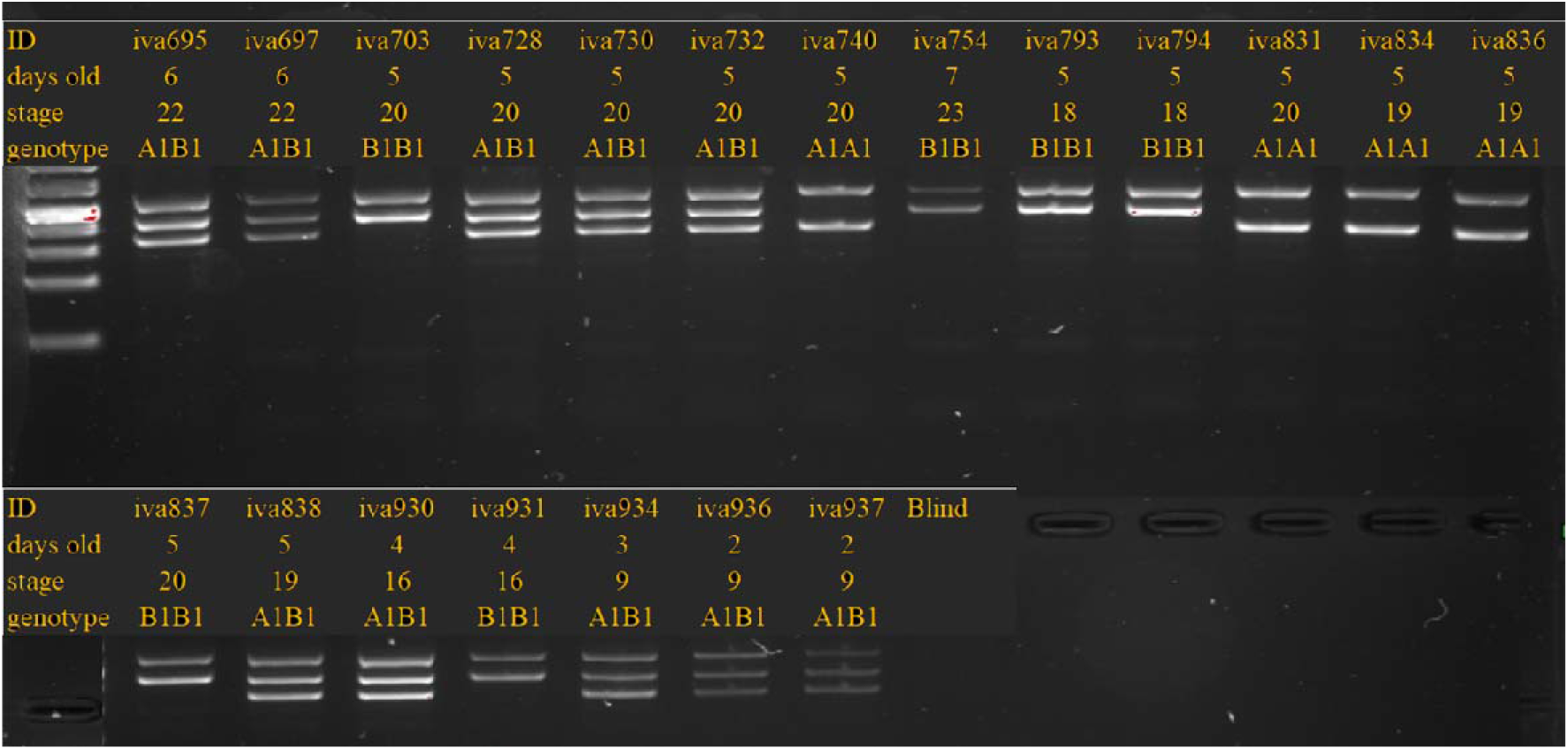
Multiplex PCR results obtained with agarose gel electrophoresis of *Triturus* embryos after micro-CT scanning, covering the period from two to seven days since oviposition and embryonic stages from the beginning of gastrulation (stage 9) to the mid tailbud phase (stage 23). Three bands are visible for heterozygous 1A1B embryos, corresponding to all three loci from top to bottom – PLEKHM1 (a 1A marker, 336 bp), NAGLU (a 1B marker, 416 bp) and CDK17 (a control marker, 537 bp). Two bands are visible for homozygous embryos. In 1A1A bands correspond to the CDK17 and PLEKHM1, and in 1B1B they correspond to the CDK17 and NAGLU.

### 3.4. Embryos 3D model reconstruction

The micro-CT data was of high resolution, producing 3D virtual slices which could be used for further anatomical analyses and segmentation of 3D models, using both a manual approach in Avizo and AI-segmentation in Dragonfly.

#### 3.4.1 Preliminary geometric morphometric analyses of arrested development

The preliminary analyses conducted on a subsample of the dataset showed that 3D surface models of embryo external morphology were suitable for geometric morphometric analyses of arrested development. In the analysis of three embryonic stages, with all three genotypes represented at each stage, the first two principal components explained approximately77% of the total variation (Supplementary Figure S1A). Embryonic stages were well separated in morphospace, with genotypes mostly clustering together. Along the PC1 axis, which separated stage 22, the shape changes were related to the overall head and body width and to the position of the head and tail. Stage 20 differed along the PC2 axis, with a more rounded body, a less prominent tail bud, and a reduced relative head size (Supplementary Figure S1B). Within-stage analyses revealed significant genotype-related shape differences at stage 22 (P = 0.018), with a difference between genotypes 1A1B and 1A1A (Procrustes distance = 0.2891, P = 0.01). Sample sizes within stages were low (8–9 embryos), with genotype 1A1A represented by only two individuals at stages 20 and 24, which can reduce statistical support for genotype effects at these stages. Still, genotype explained a substantial proportion of within-stage shape variation (R² = 0.44–0.72 across stages), indicating that genotype-related shape variation may occur across the examined tailbud stages.

#### 3.4.2 Manual vs AI 3D model production

No significant size or shape differences were detected between models produced by manual and AI-based segmentation in Avizo and Dragonfly software (P > 0.05 for both size and shape; Supplementary Figure S2).

## 4. Discussion

We present a workflow for embryo scanning, genotyping and 3D model reconstruction throughout embryonic development. We test this protocol on over 500 embryos of *Triturus* newts, salamanders that possess a remarkable evolutionary feature: a balanced lethal system that causes mortality 50% of embryos during the tailbud phase (Horner and Macgregor, 1985; Sessions et al., 1988; Wielstra, 2020; de Visser et al., 2025; France et al., 2025). To be able to understand how this system affects embryonic development and organogenesis, i.e. how mortality occurs, we require a standardized protocol for embryos scanning and genotyping. Each embryo needs to be genotyped after scanning, to determine if it would in principle have been able to survive the balanced lethal system (being heterozygous for the polymorphic chromosome 1) or would have been predetermined to experience arrested development and death (being homozygous). Our refinement and application of an existing micro-CT scanning protocol (Green et al., 2017), combined with a genotyping protocol specifically developed for *Triturus* embryos (Meilink et al., 2025), enables inclusion across embryonic stages, demonstrating that whole-development 3D imaging is feasible, even in fragile, non-model vertebrate systems.

### 4.1. Amphibian eggs

Amphibian embryos present unique challenges for large-scale 3D imaging due to their structural characteristics. Amphibian eggs generally have a similar structure, consisting of an ovum (*vitellus*) and a range of protective layers (semipermeable membranes), which offer protection against external threats such as environmental changes or predators. The first protective layer surrounding the ovum is the vitelline or fertilisation membrane, which is produced by the ovary, while the oviduct produces additional layers. The size of the ovum and the number of protective layers differ among taxa. Most protective layers are present throughout embryogenesis and the prehatching period, up to hatching, when hatchlings break through the membranes and start to swim (Duellman and Trueb, 1994). The protective membranes represent methodological issues for all parts of the process – fixation, staining, scanning and reconstruction of 3D surface models.

Compared with mouse embryos (Green et al., 2017), the presence of protective membranes in *Triturus* embryos may affect the fixation process in several ways. First, longer fixation times were required to allow sufficient penetration of the fixative (overnight for mouse embryos versus 48–72 h for *Triturus* embryos). Second, while mouse embryos were continuously rotated during fixation to reduce the risk of flattening against the vial wall (Green et al., 2017), good preservation of *Triturus* embryos, specifically for ectodermal layer, was achieved without rotation. One possible explanation is that the surrounding membranes may provide protection against flattening. Also, differences in size and structural organization between mouse and *Triturus* embryos may influence the response to mechanical movement during fixation. Although we explored several fixation regimes, preservation quality was not assessed using standardized quantitative criteria, and the different conditions were not compared in a controlled experimental design. Therefore, our observations regarding the apparent benefits of prolonged fixation without rotation remain preliminary. Further experiments would be needed to determine the underlying mechanisms and to clearly identify optimal conditions.

Removing protective layers before fixation is possible either mechanically or by using specific chemicals (Sone et al., 1997; Casco-Robles et al., 2011; Hayashi et al., 2019). However, due to the specific fixation and genotyping protocols, chemical procedures were not considered, while mechanical removal is time-consuming for large number of embryos and usually results in at least some tissue damage (pers. obs.). We find the most efficient solution to be to fix, stain and scan whole eggs and subsequently remove the protective layers digitally during the segmentation process. Although segmentation and reconstruction of surface models can be performed using a deep learning protocol in Dragonfly software (Appendix 2), in some cases (parts of) the protective layers still need to be removed manually during post-processing, as the protective egg layers have contrast similar to that of tissues in the virtual slices.

### 4.2. Staining agents

The aforementioned protective layers of amphibian eggs could also present a barrier to staining agents, which would pose a challenge for high-resolution imaging. We tested PTA and iodine-based staining, and the latter proved to be more efficient. A similar outcome has been observed for mouse cardiac tissue, where, in addition to the prolonged staining time, the overall staining intensity achieved with PTA was notably lower compared to iodine. In contrast, iodine-based staining offers a faster and more efficient alternative (Doost and Arnolda, 2021). For *Triturus* embryos, PTA requires several months to penetrate the protective egg layers, making it impractical for large-scale embryo screening. Iodine-based staining produces satisfactory tissue contrast after only 18 hours, demonstrating that this approach is suitable for relatively rapid staining of large embryo series.

Although iodine can cause shrinkage of soft tissues (Vickerton et al., 2013), Green et al. (2017) demonstrated that fixation of embryos with PAXgene Tissue Fixative, followed by staining in a PAXgene Tissue Stabilizer containing 1% iodine, reduces tissue distortion. Recently, Tovar et al. (2025) applied a similar methodology using the PAXgene Tissue System combined with iodine-based staining to scan embryos of another salamander genus, *Eurycea*, focusing on eye reduction at later embryonic stages, corresponding to the late tailbud and prehatching phases described for *T. ivanbureschi*. Their study validates the reliability of iodine-based staining and PAXgene fixation for imaging late-stage salamander embryos. In this study, we demonstrated that high-quality scanning is possible not only for late-stage embryos, but also embryos from the zygote stage (diameter around 1 mm) throughout embryonic development.

### 4.3. Developmental phases

Our protocol for embryo scanning and genotyping produces variable results across developmental phases, reflecting the intrinsic biological properties of the embryos and possible technical limitations. Overall, our observations highlight a strong association between embryonic developmental stage and the success of imaging and genotyping. Early embryonic stages are inherently fragile, limiting both complete structural reconstruction (during cleavage, neurulation, gastrulation and early tailbud phases) and genotyping (cleavage), while stages from the mid tailbud phase and onwards are more robust. However, the preservation requirements for visualizing internal anatomy are not necessarily the same as those required for accurate 3D reconstruction of external morphology.

The morphological fragility of young embryos could be explained by a particular vulnerability to physical stress of early blastomeres, as they are mechanically sensitive (Beloussov et al., 1975). However, major processes of morphogenesis during cleavage, gastrulation and neurulation, such as cell migration and tissue folding (Gilbert, 2010), are sufficiently robust to endure fixation and scanning, although minor mechanical stresses can still lead to artifacts. During the early tailbud phase, some embryos exhibit tissue breaks and minor shape distortions, yet external morphology and internal anatomy can be reconstructed. This phase corresponds to active morphogenetic remodeling, including somite segmentation and neural tube elongation (Gilbert, 2010; Bénazéraf and Pourquié, 2013; Beck, 2014), which may explain the observed sensitivity to mechanical stress. By the mid and late tailbud stages, as well as the prehatching phase, embryos are generally well-preserved. The increased structural organization and tissue stiffness at these later stages likely reduce sensitivity to technical manipulation.

Genotyping is not feasible in the earliest cleavage stages (up to eight-cell stage) and only partially successful in later cleavage stages. Although previous studies have generally reported no substantial DNA degradation following conventional micro-CT scanning (Hall et al., 2015; Immel et al., 2016; Sumner-Rooney et al., 2019), Hsu et al. (2016) reported DNA fragmentation in iodine-stained, micro-CT-scanned mouse embryos during early organogenesis. They achieved successful genotyping using shorter PCR amplicons (<100 bp).

However, those mouse embryos were developmentally more advanced than the cleavage-stage *Triturus* embryos examined here, which contain relatively little DNA due to their small number of cells. Cell proliferation during cleavage is rapid (Gilbert, 2010) and embryonic stages are succeeding through the first day up to the last cleavage stage at stage 8 (Vučić et al., 2024). After germ layers start to form at the onset of gastrulation (from second day since oviposition), sufficient nuclear DNA quantity is available for consistent genotyping. Thus, the potential effects of sample preparation, including staining and micro-CT exposure, on genotyping success at early embryonic stages warrant further investigation.

### 4.4. Further analyses

Data obtained using our protocol can be applied to 3D histological and histopathological studies, as the resulting virtual slices provide sufficient resolution and contrast to allow observation of morphogenetic processes at the cellular level, from zygote to hatchling. To further advance the in-depth study of organogenesis, emerging AI approaches, particularly deep learning using convolutional neural networks (Moen et al., 2019; Du et al., 2020), offer potential for substantially enhancing the quality and interpretability of virtual histological data derived from micro-CT scanning.

The morphometric analyses presented here were intentionally performed on a subset of embryos during tailbud phase as a proof of concept, to demonstrate that our workflow can produce high-quality 3D surface models, suitable for downstream quantitative analyses. Although these analyses are preliminary, several potential differences are recorded among genotypes, suggesting that genotype could influence the rate and progression of morphogenesis. Given the limited sample size, we do not intend these analyses to provide definitive evidence of genotype-associated morphological differences. Instead, they illustrate the feasibility and utility of the proposed workflow for future studies investigating genotype–phenotype relationships. Increasing the number of embryonic stages and the number of embryos per genotype will be necessary to robustly assess the consistency of these effects.

The possible limitation of this protocol is that quality of external shape reconstructions is largely dependent on embryonic stage and preservation of embryos. However, we demonstrate that both manually and AI-segmented 3D surface models are suitable for subsequent morphometric analyses at least from the tailbud phase onwards. . To further test equivalence of the two segmentation approaches, a specific framework and/or direct segmentation accuracy metrics would be required. The potential advantages of AI-based segmentation in terms of reducing manual workload and increasing turnover time should also be evaluated in dedicated studies involving multiple operators with different levels of experience, standardized imaging datasets, and predefined criteria for correction and quality control. Furthermore, the potential of AI-based methods for the automatic detection and reconstruction of damaged tissue during 3D segmentation and model generation (e.g. Pu et al., 2010; Joshi et al., 2025) should be further investigated.

Our findings have direct implications for studying the balanced lethal system in *Triturus* newts. Comparing morphological and genotypic patterns across all embryonic stages provides insight into the timing and mechanisms of mortality, identifies critical periods of organogenesis, and enables reconstruction of developmental trajectories in embryos that survive or arrest. The major obstacle in embryo screening in the *Triturus* balanced lethal system is obtaining a sufficient number of embryos of each genotype at every embryonic stage, as genotyping can only be performed after micro-CT scanning. Under Mendelian segregation, the expected embryonic genotype ratio is 1:2:1 (1A1A:1A1B:1B1B) (Macgregor and Horner, 1980; Berdan et al., 2022; Meilink et al., 2025). However, pronounced stochastic variation in relatively small datasets sizes means that these proportions are often not achieved (Table 1). For example, at stage 23, 46 embryos had to be scanned to obtain five 1A1A embryos. An important advantage of the present protocol is that genotyping results become available shortly after scanning, allowing the number of embryos per genotype to be monitored and increasing the number of embryos to be scanned if needed.

*Triturus* is an emerging model in evolutionary developmental biology (Vučić et al., 2024). A detailed insight into embryonic development is relevant to address other evolutionary questions, such as unravelling the drivers behind the eco-morphological radiation observed across species (Arntzen, 2003; Wielstra et al., 2019) and the diverse outcomes of interspecific hybridisation, contingent on the genetic divergence between the species involved (Arntzen et al., 2014).

## 5. Conclusion

We present an integrative workflow for 3D morphological and anatomical analyses of embryonic development and embryo genotyping after micro-CT scanning. Although damage to the ectoderm and alterations in external shape were common in early embryos, these did not prevent the visualization of internal structures and their developmental changes in virtual sections. Consequently, the usefulness of micro-CT datasets in embryonic studies should not be judged solely by the quality of external morphology or the possibility of generating complete 3D surface models. Even when external reconstruction is compromised as in early embryonic phases, scans may retain valuable information for investigating internal development and organogenesis. For the tailbud stages, we demonstrate that the 3D models can be used for downstream analyses, such as shape analyses and comparative embryology. The obtained data provide opportunities for quantitative analyses and modelling of spatiotemporal patterns of organogenesis across embryonic stages. Although demonstrated here in a non-model amphibian, the approach is not restricted to *Triturus*. More broadly, it can be applied to developmental systems in which there is a need to characterize morphological and anatomical changes across an extended developmental sequence and to compare these trajectories among genetic or other biological lineages. This combination is particularly useful for investigating developmental and evolutionary questions such as developmental divergence, genotype-dependent variation, and the emergence of phenotypic differences during ontogeny.

## Acknowledgements

We thank Marija Drobnjaković, Marko Bugarčić, Nikola Bajler and Antonija Avdalović, as well as many undergraduate students at the University of Belgrade – Faculty of Biology, for assistance during the experiments. We thank Willem Meilink for help with genotyping protocol,Andres Rivera Quiroz for help with Dragonfly software and Anna Kros for occasional assistance with sample preparation. This work was supported by the Naturalis Biodiversity Center (Martin and Temminck Fellowship), the Dutch Research Council – NWO (ENW-M1 grant OCENW.M20.090), the European Research Council (ERC) under the European Union’s Horizon 2020 research and innovation programme (grant agreement No [802759]) and the Serbian Ministry of Science, Technological Development and Innovation (grants Nos. 451-03-33/2026-03/200178, 451-03-34/2026-03/200178, 451-03-33/2026-03/200007).

## References

Adams DC, Collyer ML, Kaliontzopoulou A, Baken EK. *geomorph*: Software for geometric morphometric analyses. R package version 4.0.10. Published 2025. Accessed via https://cran.r-project.org/package=geomorph.

Arntzen JW, Wielstra B, Wallis GP. The modality of nine *Triturus* newt hybrid zones assessed with nuclear, mitochondrial and morphological data. Biol J Linn Soc. 2014;113(2), 604–622. 10.1111/bij.12358

Arntzen JW. *Triturus cristatus* Superspezies-Kammolch-Artenkreis. *Triturus cristatus* (Laurenti, 1768) – Nördlicher Kammolch, *Triturus carnifex* (Laurenti, 1768) – Italienischer Kammolch, *Triturus dobrogicus* (Kiritzescu, 1903) – Donau-Kammolch, *Triturus karelinii* (Strauch, 1870) – Südlicher Kammolch). In: Grossenbacher K, Thiesmeier B, eds. Handbuch der Reptilien und Amphibien Europas. Schwanzlurche IIA. Aula-Verlag; 2003:2421–2514.

Baken EK, Collyer ML, Kaliontzopoulou A, Adams DC. geomorph v4.0 and gmShiny: enhanced analytics and a new graphical interface for a comprehensive morphometric experience. Methods Ecol Evol. 2021;12(12):2355–2363. 10.1111/2041-210X.13723

Beck CW. Development of the vertebrate tailbud. Wiley Interdiscip Rev Dev Biol. 2014;4(1):33–44. 10.1002/wdev.163

Beloussov LV, Dorfman JG, Cherdantzev VG. Mechanical stresses and morphological patterns in amphibian embryos. Development. 1975;34(3):559–574. 10.1242/dev.34.3.559

Bénazéraf B, Pourquié O. Formation and segmentation of the vertebrate body axis. Annu Rev Cell Dev Biol. 2013;29:1–26. 10.1146/annurev-cellbio-101011-155703

Berdan EL, Blanckaert A, Butlin RK, Flatt T, Slotte T, Wielstra B. Mutation accumulation opposes polymorphism: supergenes and the curious case of balanced lethals. Phil. Trans. R. Soc. B. 2022;377(1856):20210199.

Casco-Robles MM, Yamada S, Miura T, Nakamura K, Haynes T, Maki N, Del Rio-Tsonis K, Tsonis PA, Chiba C. Expressing exogenous genes in newts by transgenesis. Nat Protoc. 2011;6(5):600–608. 10.1038/nprot.2011.334

Collyer ML, Adams DC. RRPP: an R package for fitting linear models to high-dimensional data using residual randomization. Methods Ecol Evol. 2018;9(7):1772–1779. 10.1111/2041-210X.13029

Collyer ML, Adams DC. *RRPP*: Linear model evaluation with randomized residuals in a permutation procedure. R package version 2.0.4. Published 2024. Accessed via https://cran.r-project.org/package=RRPP.

D’Amen M, Vignoli L, Bologna MA. Normal development and chromosome No. 1 syndrome in *Triturus carnifex carnifex*. Ital J Zool. 2006;73(4):325–333. 10.1080/11250000600973410

de Visser MC, France J, Paulouskaya O, Brown T, Fahrbach M, van der Ploeg C, Wielstra B. Conserved gene content and unique phylogenetic history characterize the ‘bloopergene’ underlying *Triturus*’ balanced lethal system. bioRxiv. 2025. 10.1101/2024.10.25.620277

Descamps E, Sochacka A, De Kegel B, Van Loo D, Van Hoorebeke L, Adriaens D. Soft tissue discrimination with contrast agents using micro-CT scanning. Belg J Zool. 2014;144(1):20–40. 10.26496/bjz.2014.63

Dickinson ME, Flenniken AM, Ji X, Teboul L, Wong MD, White JK, Meehan TF, Weninger WJ, Westerberg H, Adissu H, Baker CN. High-throughput discovery of novel developmental phenotypes. Nature. 2016;537(7621):508–514. 10.1038/nature19356

Doost A, Arnolda L. Iodine staining outperforms phosphotungstic acid in high-resolution micro-CT scanning of postnatal mouse cardiac structures. J Med Imaging. 2021;8(2):027001. 10.1117/1.JMI.8.2.027001

Du G, Cao X, Liang J, Chen X, Zhan Y. Medical image segmentation based on U-Net: a review. J Imaging Sci Technol. 2020;64(2):020508. 10.2352/J.ImagingSci.Technol.2020.64.2.020508

du Plessis A, Broeckhoven C, Guelpa A, Le Roux SG. Laboratory X-ray micro-computed tomography: a user guideline for biological samples. Gigascience. 2017;6(6):gix027. 10.1093/gigascience/gix027

Duellman WE, Trueb L. Biology of amphibians. JHU Press; 1994.

Ertürk A. Deep 3D histology powered by tissue clearing, omics and AI. Nat Methods. 2024;21(7):1153–1165. 10.1038/s41592-024-02327-1

Fedorov A, Beichel R, Kalpathy-Cramer J, Finet J, Fillion-Robin JC, Pujol S, Bauer C, Jennings D, Fennessy F, Sonka M, Buatti J. 3D Slicer as an image computing platform for the Quantitative Imaging Network. Magn Reson Imaging. 2012;30(9):1323–1341. 10.1016/j.mri.2012.05.001

France J, de Visser MC, Arntzen JW, Babik W, Cvijanović M, Ivanović A, Smith J, Vučić T, Wielstra B. The balanced lethal system in *Triturus* newts originated in an instantaneous speciation event. bioRxiv. 2025. 10.1101/2024.10.29.620207

Gignac PM, Kley NJ. Iodine-enhanced micro-CT imaging: Methodological refinements for the study of the soft-tissue anatomy of post-embryonic vertebrates. J Exp Zool B Mol Dev Evol. 2014;322(3):166–76.

Gignac PM, Kley NJ, Clarke JA, Colbert MW, Morhardt AC, Cerio D, Cost IN, Cox PG, Daza JD, Early CM, Echols MS, Henkelman RM, Herdina AN, Holliday CM, Li Z, Mahlow K, Merchant S, Müller J, Orsbon CP, Paluh DJ, Thies ML, Tsai HP, Witmer LM. Diffusible iodine-based contrast-enhanced computed tomography (diceCT): an emerging tool for rapid, high-resolution, 3D imaging of metazoan soft tissues. J Anat. 2016;228(6):889-909. 10.1111/joa.12449

Gilbert SF. Developmental Biology. 9th ed. Sinauer Associates; 2010.

Green RM, Leach CL, Hoehn N, Marcucio RS, Hallgrímsson B. Quantifying three-dimensional morphology and RNA from individual embryos. Dev Dyn. 2017;246(5):431–436. 10.1002/dvdy.24487

Gündisch S, Schott C, Wolff C, Tran K, Beese C, Viertler C, Zatloukal K, Becker KF. The PAXgene tissue system preserves phosphoproteins in human tissue specimens and enables comprehensive protein biomarker research. PLoS One. 2013;8(3):e60638. 10.1371/journal.pone.0060638

Hall AC, Sherlock E, Sykes D. Does Micro-CT scanning damage DNA in museum specimens? J Nat Sci Collect. 2015;2:22–29.

Handschuh S, Glösmann M. Mouse embryo phenotyping using X-ray microCT. Front Cell Dev Biol. 2022;10:949184. 10.3389/fcell.2022.949184

Hayashi T, Nakajima M, Kyakuno M, Doi K, Manabe I, Azuma S, Takeuchi T. Advanced microinjection protocol for gene manipulation using the model newt *Pleurodeles waltl*. Int J Dev Biol. 2019;63(6-7):281–286. 10.1387/ijdb.180297th

Horner HA, Macgregor HC. Normal development in newts (*Triturus*) and its arrest as a consequence of an unusual chromosomal situation. J Herpetol. 1985;19(2):261–270. 10.2307/1564180

Hsu CW, Wong L, Rasmussen TL, Kalaga S, McElwee ML, Keith LC, Bohat R, Seavitt JR, Beaudet AL, Dickinson ME. Three-dimensional microCT imaging of mouse development from early post-implantation to early postnatal stages. Dev Biol. 2016;419(2):229–236. 10.1016/j.ydbio.2016.09.011

Immel A, Le Cabec A, Bonazzi M, Herbig A, Temming H, Schuenemann VJ, Bos KI, Langbein F, Harvati K, Bridault A, Pion G. Effect of X-ray irradiation on ancient DNA in sub-fossil bones – Guidelines for safe X-ray imaging. Sci Rep. 2016;6:32969. 10.1038/srep32969

Islam T, Hafiz MS, Jim JR, Kabir MM, Mridha MF. A systematic review of deep learning data augmentation in medical imaging: recent advances and future research directions. Healthc Anal. 2024;5:100340. 10.1016/j.health.2023.100340

Joshi S, Forjaz A, Han KS, Shen Y, Queiroga V, Selaru FA, Gérard M, Xenes D, Matelsky J, Wester B, Barrutia AM. InterpolAI: deep learning-based optical flow interpolation and restoration of biomedical images for improved 3D tissue mapping. Nat Methods. 2025;22(7):1556–67. 10.1038/s41592-025-02712-4

Keklikoglou K, Arvanitidis C, Chatzigeorgiou G, Chatzinikolaou E, Karagiannidis E, Koletsa T, Magoulas A, Makris K, Mavrothalassitis G, Papanagnou ED, Papazoglou AS. Micro-CT for biological and biomedical studies: a comparison of imaging techniques. J Imaging. 2021;7(9):172. 10.3390/jimaging7090172

Lesciotto KM, Motch Perrine SM, Kawasaki M, Stecko T, Ryan TM, Kawasaki K, Richtsmeier JT. Phosphotungstic acid-enhanced microCT: optimized protocols for embryonic and early postnatal mice. Dev Dyn. 2020;249(4):573–585. 10.1002/dvdy.136

Macgregor HC, Horner H. Heteromorphism for chromosome 1, a requirement for normal development in crested newts. Chromosoma. 1980;76(2):111–122. 10.1007/BF00293412

Maes A, Balcaen T, Pestiaux C, Mazy L, Leyssens L, Pétré M, Joos de ter Beerst V, Hoffmann D, Pyka G, Kerckhofs G. X-ray-based 3D histo(patho)logy using contrast-enhanced microCT. In: *Bioimaging in Tissue Engineering and Regeneration*. Springer Nature Switzerland; 2025:1-43. 10.1007/978-3-031-91544-4_9

Mathieson W, Marcon N, Antunes L, Ashford DA, Betsou F, Frasquilho SG, Kofanova OA, McKay SC, Pericleous S, Smith C, Unger KM. A critical evaluation of the PAXgene tissue fixation system: morphology, immunohistochemistry, molecular biology, and proteomics. Am J Clin Pathol. 2016;146(1):25–40. 10.1093/ajcp/aqw023

Meilink WRM, de Visser MC, Theodoropoulos A, Fahrbach M, Wielstra B. Determining zygosity with multiplex Kompetitive Allele-Specific PCR (mxKASP) genotyping. Ecol Evol. 2025;15(6):e71642. 10.1002/ece3.71642

Metscher BD. MicroCT for comparative morphology: simple staining methods allow high-contrast 3D imaging of diverse non-mineralized animal tissues. BMC Physiol. 2009;9:11. 10.1186/1472-6793-9-11

Metscher BD. X-ray microtomographic imaging of intact vertebrate embryos. Cold Spring Harb Protoc. 2011;2011(12):pdb.prot067033. 10.1101/pdb.prot067033

Miaud C. Role of wrapping behavior on egg survival in three species of *Triturus* (Amphibia: Urodela). Copeia. 1994;1994(2):535–537. 10.2307/1447007

Moen E, Bannon D, Kudo T, Graf W, Covert M, Van Valen D. Deep learning for cellular image analysis. Nat Methods. 2019;16(12):1233–1246. 10.1038/s41592-019-0403-1

Paulouskaya O, Babik W, de Visser MC, Fahrbach M, Višić M, Wielstra B. Genomically localized disruption of gene expression underlies developmental meltdown in the *Triturus* balanced lethal system. bioRxiv. 2026. 10.64898/2026.12.10.772933

Pichat J, Iglesias JE, Yousry T, Ourselin S, Modat M. A survey of methods for 3D histology reconstruction. Med Image Anal. 2018;46:73–105. 10.1016/j.media.2018.02.004

Pu J, Paik DS, Meng X, Roos J, Rubin GD. Shape “break-and-repair” strategy and its application to automated medical image segmentation. IEEE Trans Vis Comput Graph. 2010;17(1):115–24. 10.1109/TVCG.2010.56

R Core Team (2025) R: A language and environment for statistical computing. R Foundation for Statistical Computing, Vienna

Rueden CT, Schindelin J, Hiner MC, DeZonia BE, Walter AE, Arena ET, Eliceiri KW. ImageJ2: ImageJ for the next generation of scientific image data. BMC Bioinformatics. 2017;18:529. 10.1186/s12859-017-1934-z

Senter-Zapata M, Patel K, Bautista PA, Griffin M, Michaelson J, Yagi Y. The role of micro-CT in 3D histology imaging. Pathobiology. 2016;83(2-3):140–147. 10.1159/000442387

Sessions SK, Macgregor HC, Schmid M, Haaf T. Cytology, embryology, and evolution of the developmental arrest syndrome in newts of the genus *Triturus* (Caudata: Salamandridae). J Exp Zool. 1988;248(3):321-334. 10.1002/jez.1402480311

Sone K, Takeshima K, Takahashi TC, Takabatake T. Temporal alteration of dose-dependent response to activin in newt animal-cap explants. Dev Genes Evol. 1997;207(3):147–155. 10.1007/s004270050102

Sumner-Rooney L, Kenny NJ, Ahmed F, Williams ST. The utility of micro-computed tomography for the non-destructive study of eye microstructure in snails. Sci Rep. 2019;9(1):15411. 10.1038/s41598-019-51909-z

Suzuki K. Overview of deep learning in medical imaging. Radiol Phys Technol. 2017;10(3):257–273. 10.1007/s12194-017-0406-5

Tovar RU, Dobbins BA, Hartman NR, Leelani S, Devitt TJ, García DM, Gignac PM, Cannatella DC, Hillis DM. Parallel sensory compensation following independent subterranean colonization by groundwater salamanders (*Eurycea*). Proc Natl Acad Sci U S A. 2025;122(23):e2504850122. 10.1073/pnas.2504850122

Vickerton P, Jarvis J, Jeffery N. Concentration-dependent specimen shrinkage in iodine-enhanced microCT. J Anat. 2013;223(2):185–193. 10.1111/joa.12068

Vučić T, Drobnjaković M, Ajduković M, Bugarčić M, Wielstra B, Ivanović A, Cvijanović M. A staging table of Balkan crested newt embryonic development to serve as a baseline in evolutionary developmental studies. J Exp Zool B Mol Dev Evol. 2024;342(7):465–482. 10.1002/jez.b.23269

Wang C, Zhang X, Zhang Y, Liu F. When imaging technology meets single-cell omics: new paradigm in developmental biology. Cell Regen. 2025;14(1):53. 10.1186/s13619-025-00276-4

Wielstra B, McCartney-Melstad E, Arntzen JW, Butlin RK, Shaffer HB. Phylogenomics of the adaptive radiation of *Triturus* newts supports gradual ecological niche expansion towards an incrementally aquatic lifestyle. Mol Phylogenet Evol. 2019;133:120–127. 10.1016/j.ympev.2018.12.032

Wielstra B. Balanced lethal systems. Curr Biol. 2020;30(13):R742-R743. 10.1016/j.cub.2020.05.011

Wong MD, Dorr AE, Walls JR, Lerch JP, Henkelman RM. A novel 3D mouse embryo atlas based on micro-CT. Development. 2012;139(17):3248–3256. 10.1242/dev.082016

