## Appendix 1 for "An integrated micro-CT and genotyping workflow for analysis of embryonic development in a non-model vertebrate"

### Segmentation manual for *Triturus* embryos in Avizo


Author: Ilias Kotoulas


The method described in this manual is mainly used for segmenting an embryo’s external surface, excluding the protective egg layers in Avizo (Thermo Fisher Scientific, version 2020.3.1). Segmentation with the watershed algorithm in this type of data can be challenging, due to the similar grayscale of the pixels of the embryo and egg layers. For this reason, a step-by-step, semi-automated methodology was developed based on the watershed algorithm, to relatively quickly and accurately separate the external surface of an embryo as one material and the egg layers as a different material, avoiding image by image manual segmentation.

The watershed algorithm is a method that automates the segmentation of images into different materials. It can be applied to 3D CT-scanning data and accelerates the process of acquiring accurate 3D models for further analysis. The simplest way to understand it is to consider any grayscale image as a topography, with topographical highs and lows that form drainage basins, based on the grayscale of the pixels. The materials are formed by “flooding” the initial basins[1].

#### Methodology

##### 1. Resampling and filtering

Upload the tiff file with the CT-tomographic data of the embryos. Before applying the method, the data must be resampled to reduce the data volume. This way the process is accelerated, while the accurate volume of the embryos is maintained. After resampling, filtering with the median filter should be applied. The iteration number of the filtering should not be too high as this might distort the geometrical characteristics of the 3D model relative to the embryos[2]. Typically, use three iterations or fewer.

##### 2. Creating the materials for segmentation

The materials for segmentation are added in the Segmentation Editor. We choose to describe three materials, one for the egg layers (membrane), one for the embryo, and one for the space between the embryo and the membrane (empty space, Fig. 1).

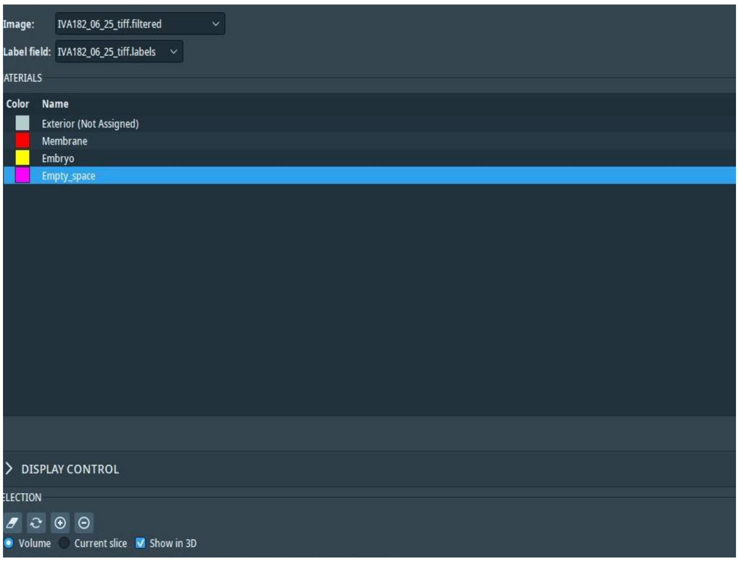

The next step is to define the initial basins that correspond to the parts we want to segment: the egg layers, the embryo, and the space in between them. For that, we use the brush tool to create the outlines of the regions we want to segment and add them to their respective materials. We can do that along all three axes of the Segmentation Editor. In this case, the outline is performed along two axes, XZ and XY (Fig. 2).

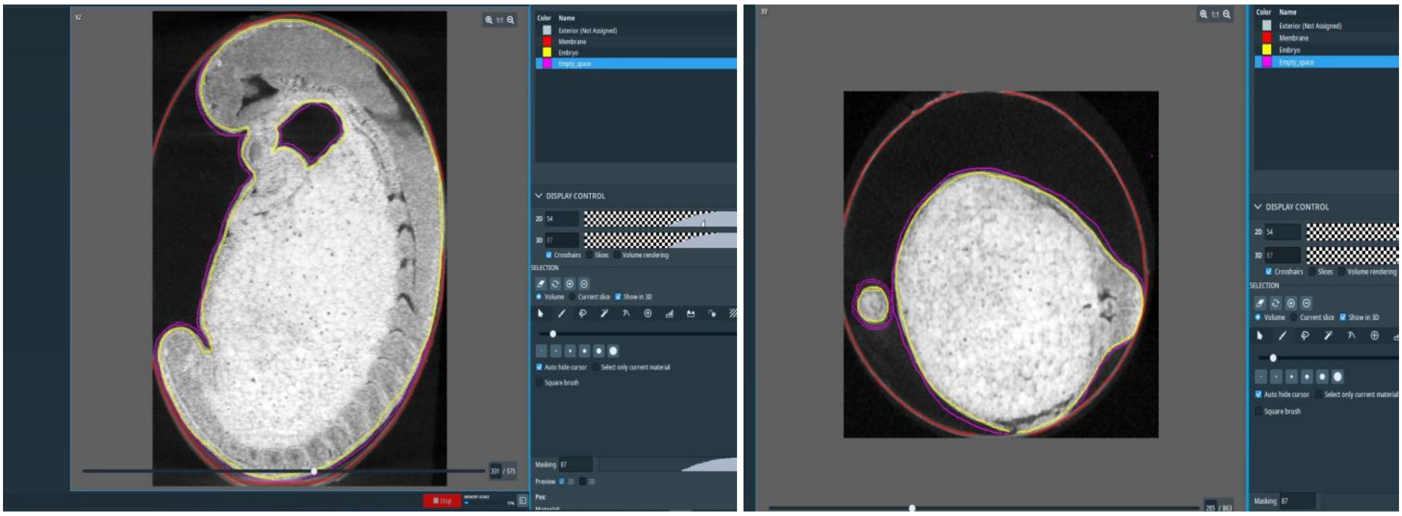


*Figure 2. Outline of the materials for segmentation of the embryos along the XZ (left) and XY (right) axis.*

#### 3. Applying the watershed algorithm

After creating the materials, we turn to the Segmentation Editor tool menu and select watershed. In the **Landscape image**, we select the **.filtered** image (in this case the **IVA182_06_25_tiff.filtered** image) and press the **Create a new gradient image** tab (Fig. 3). This process takes a few seconds. In the **Landscape image** window the image name will change to **gradientIVA182_06_25_tiff.filtered** (Fig. 4). Then press **Apply and create a new label field**. This will create a new label field with the segmented model.

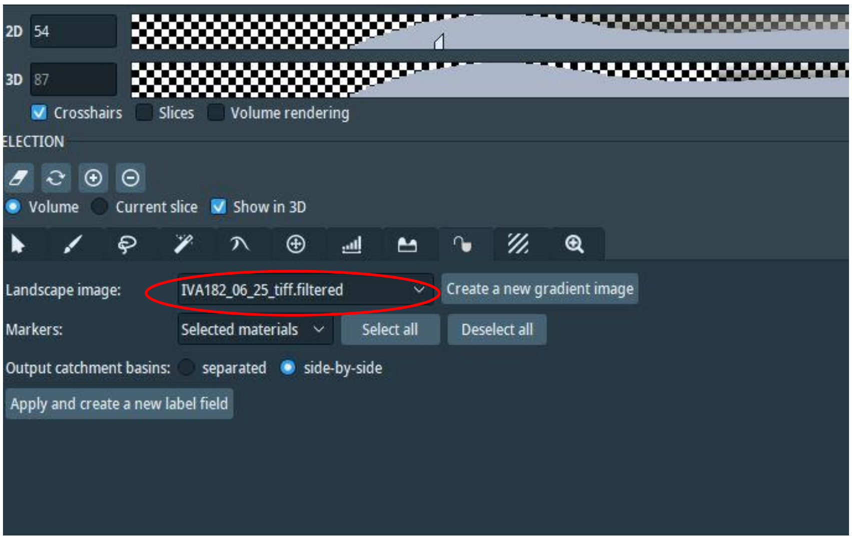


*Figure 3. Selection of the filtered image for creating the gradient image.*

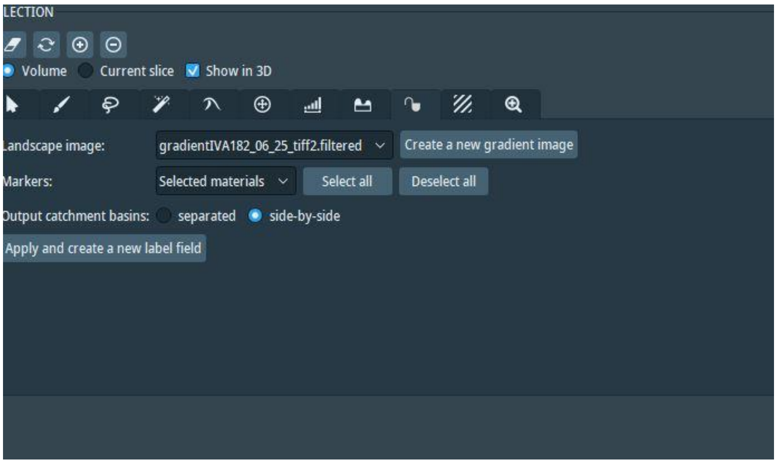


*Figure 4. The gradient image will appear in the Landscape image selection automatically. The application of the watershed algorithm will be on that image and it creates a new label field.*

#### 4. Model corrections

In this case, the embryo material embedded a small portion of the membrane in the dorsal part of the embryo (Fig. 5). When imagining that the materials in the watershed algorithm behave like liquids in basins, then this embedding of the membrane occurred because the embryo material “spilled” into the membrane material.

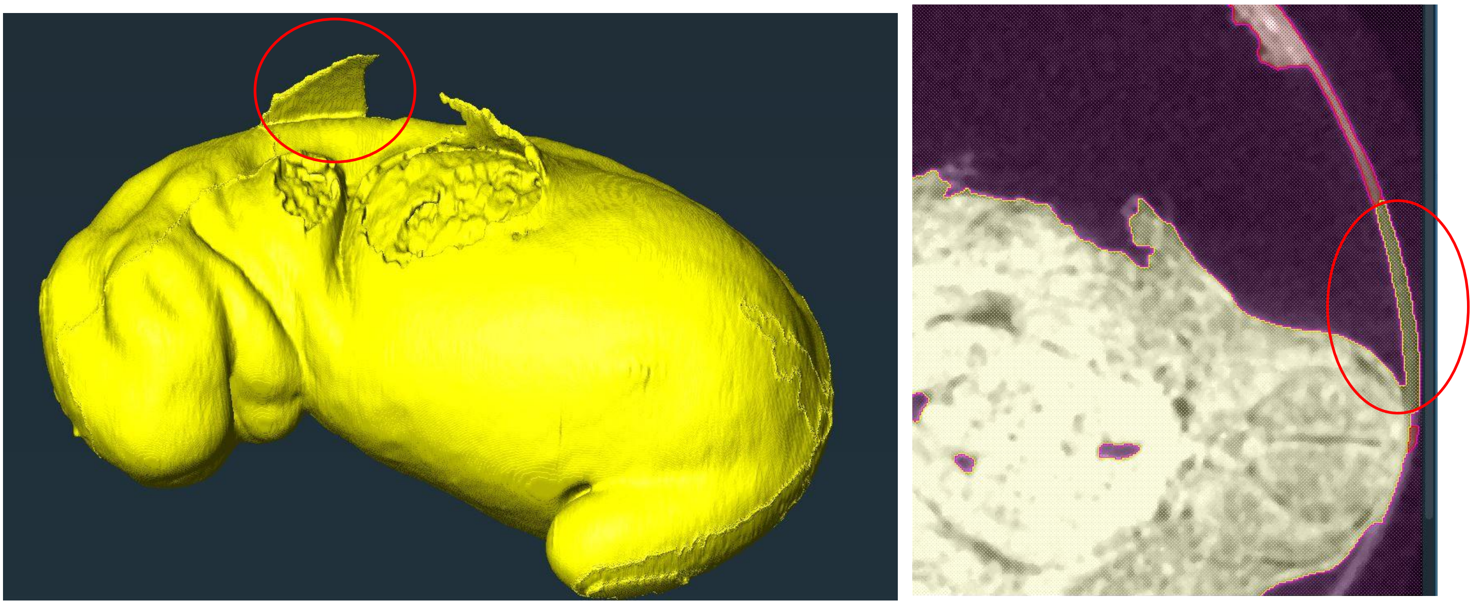

*Figure 5. The 3D surface model of the embryo (left), and a 2D virtual slice in the Segmentation Editor with the segmented materials on display (right). In the red circles the embedded part of the membrane in the embryo material on the dorsal side is highlighted.*

To correct this we must go back to our initial data in the label fields. In the label field of the Segmentation editor, we again select the **IVA_06_25_tiff.labels** and the **IVA182_06_25_tiff.filtered** image (Fig. 6).

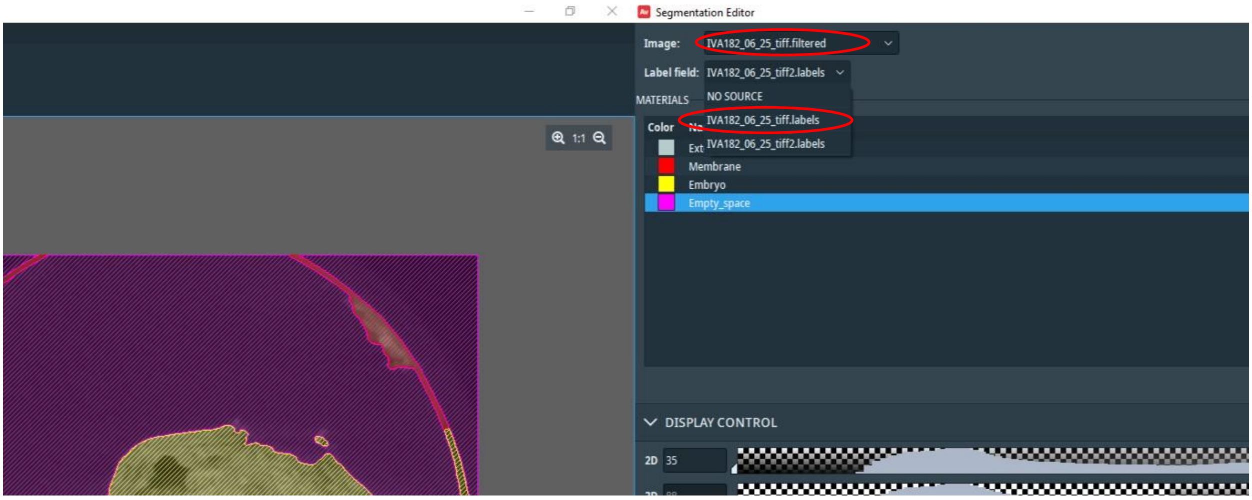


*Figure 6. Selection of initial data label and filtered image in red circles.*

To correct the embryo material, we find the stack of images in the Segmentation Editor where the “spillage” happens and with the brush tool we add small outlines to the area where the “spillage” occurs (Fig. 7). We can do that in a series of images of the stack, but typically 4-5 are enough. That additional material acts as a “dam” that prevents the “spillage” of material in the regions that are susceptible to ”spillage”.

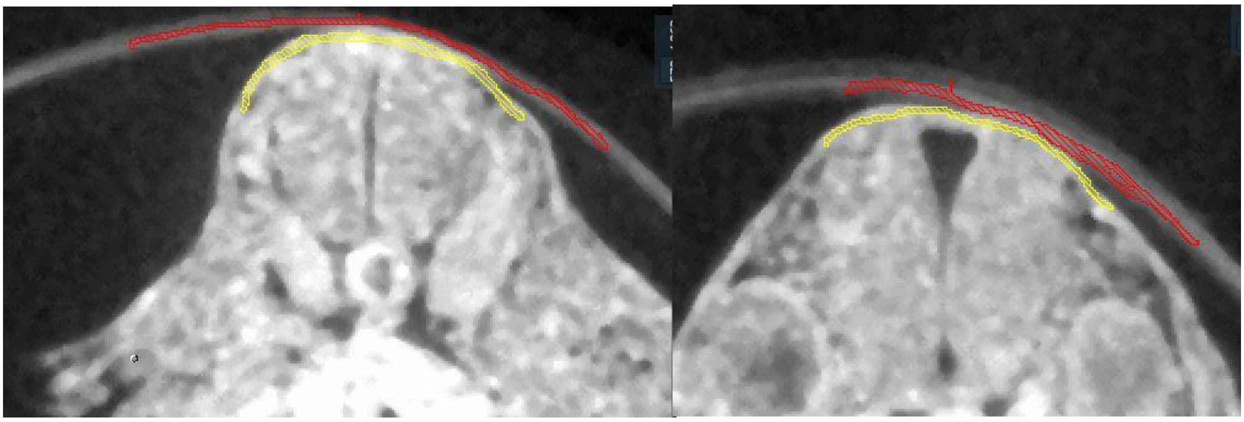

*Figure 7. Two images of the region where the “spillage” occurs with the outlines that will prevent it added.*

Then we repeat the watershed algorithm method, the same way we did before. Make sure that in the Landscape image the **.filtered** image is selected (Fig. 8), because the **gradient** image is automatically selected for the first watershedi.

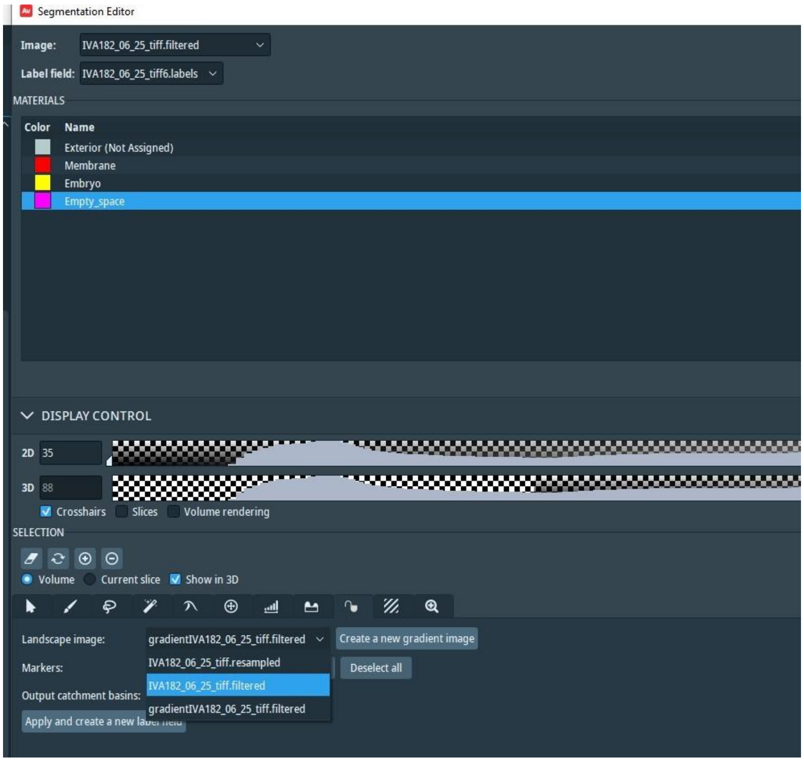


*Figure 8. Selection of the filtered Landscape image.*

If successful, the material will be automatically corrected (Fig.9).

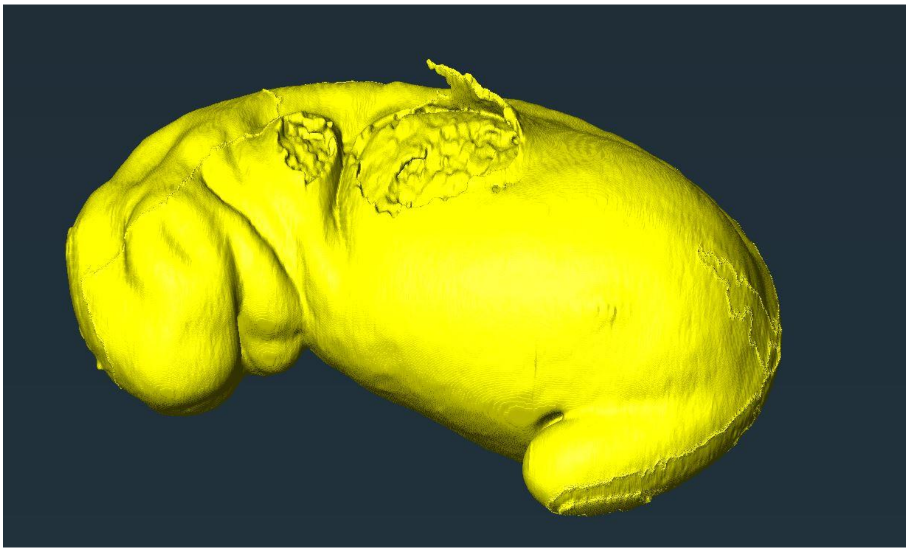

*Figure 9. The 3D surface model of the embryo after correction.*

The “spillage” also happened in the head region of the embryo. In this case, the empty space material “spilled” into the embryo material (Fig.10). We repeat the same method as before, and we place the “dams” that prevent the “spillage” (Fig.11).

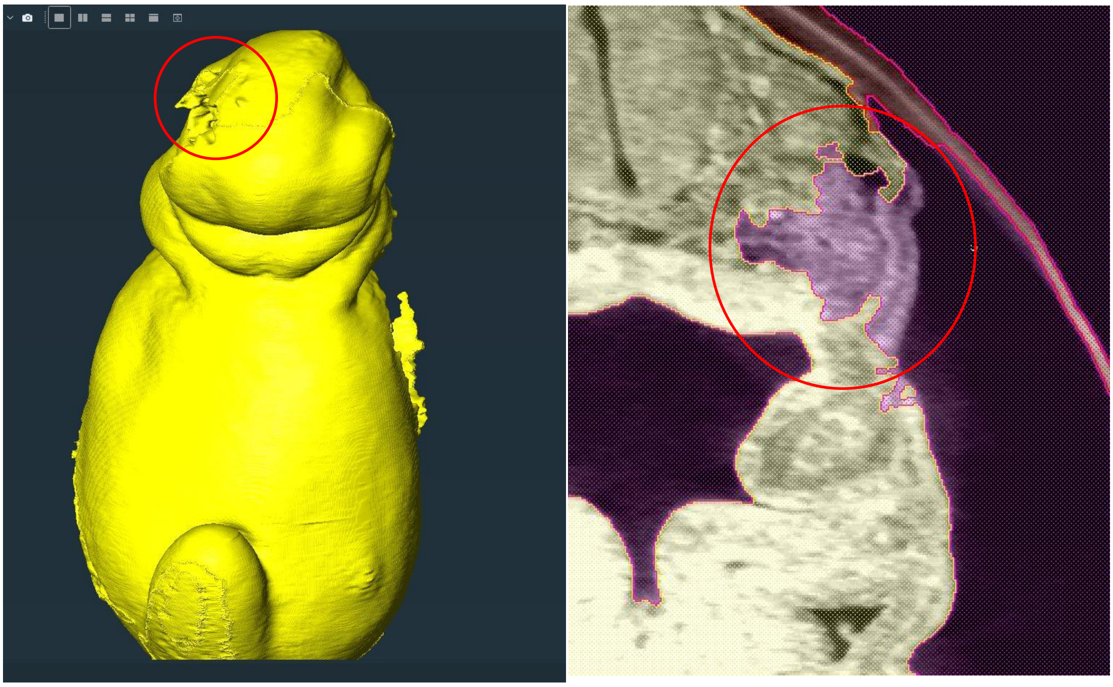

*Figure 10. Spillage of the empty space material in the embryo material in the head region. The 3D surface model of the embryo (left), and a 2D virtual slice in the Segmentation Editor with the segmented materials on display. In the red circles the spillage of the empty space material into the embryo material is highlighted.*

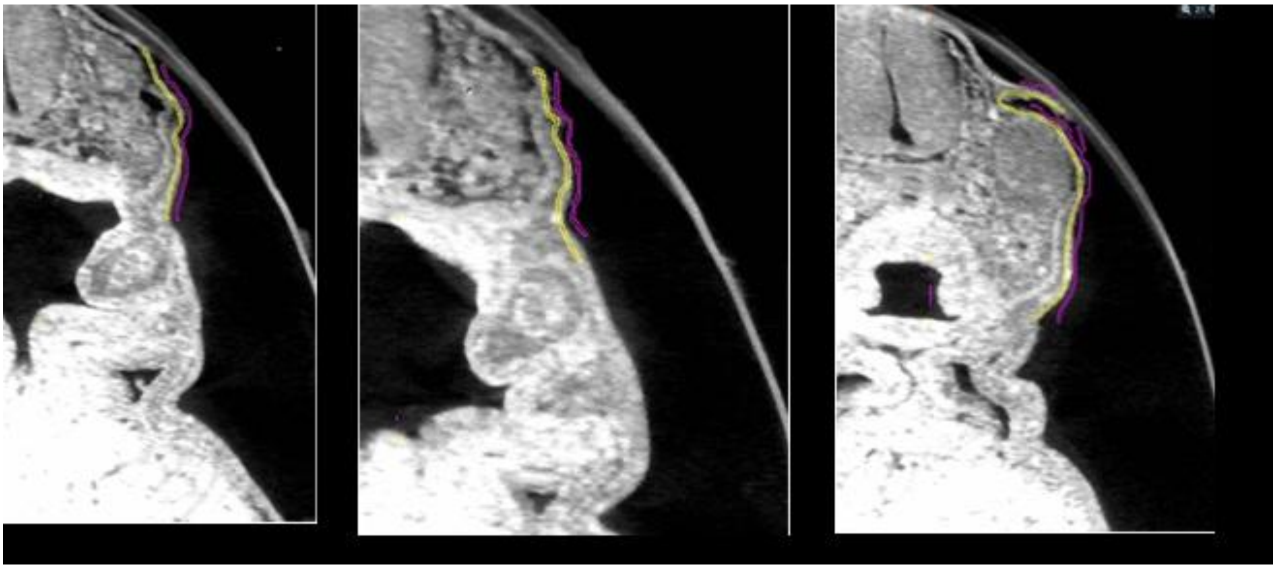

*Figure 11. Images of the region where the “spillage” occurs with the outlines that will prevent it added.*

In this case, the correction was not as complete as the first example (Fig.12). We can correct the remaining material by using manual segmentation methods, such as the brash tool, or by repeating the process with more dams.

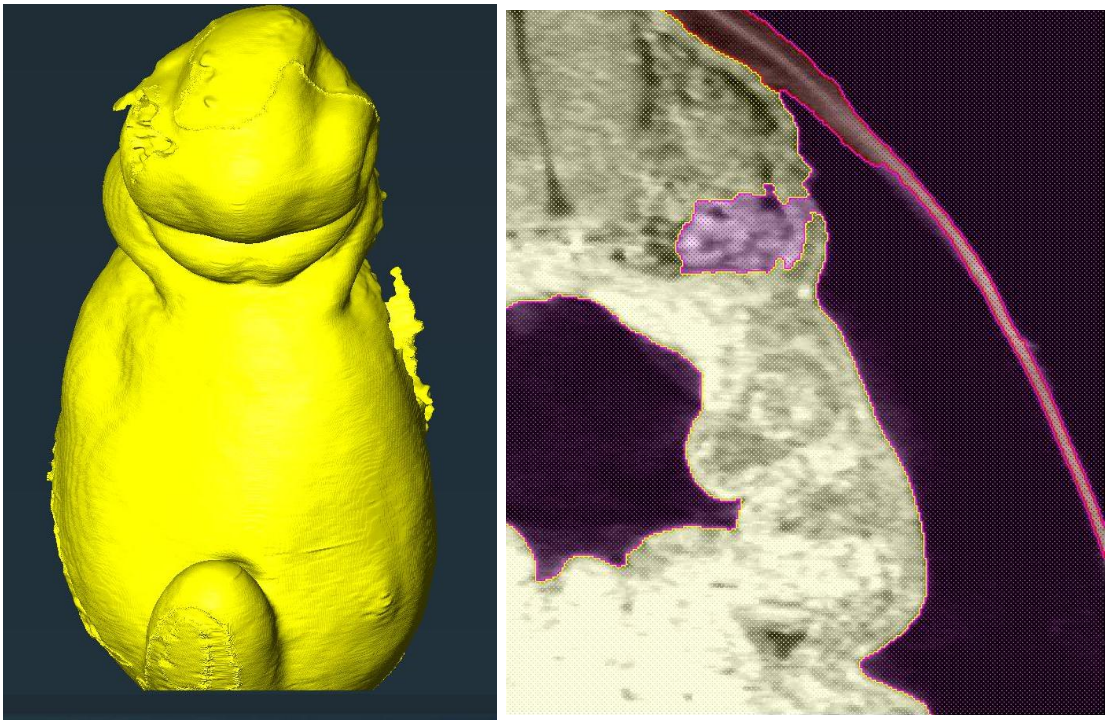

*Figure 12. The 3D surface model of the embryo (left), and a 2D virtual slice (right) with the displayed materials after correction.*

#### 5. Limitations of the method and recommendations

The application of this method is limited to the quality of the CT-tomographic data. Image stacks with a lot of artifacts or images out of focus will limit the effectiveness of the algorithm in separating the materials and extended “spillages” will occur. Additionally, embryos in later stages of development (stage 24 and onwards) exhibit tissues with a variety of densities and, therefore, different grayscales, especially between the dorsal and the ventral region. In that case, the division of the embryo material into two materials can be applied, although that is not always successful. Typically, it is more time-efficient to correct small spillages by using manual segmentation methods, such as the brash tool. In the case of good quality CT-tomographic data, the method is efficient in creating accurate 3D models.

Literature


1. Kornilov, A., Safonov, I. & Yakimchuk, I. A Review of Watershed Implementations for Segmentation of Volumetric Images. *J. Imaging* **8**, 127 (2022).

2. Boles, W. W., Kanefsky, M. & Simaan, M. A reduced edge distortion median filtering algorithm for binary images. *Signal Process.* **21**, 37–47 (1990).
