## Appendix 2 for "An integrated micro-CT and genotyping workflow for analysis of embryonic development in a non-model vertebrate"

### Deep learning segmentation manual for *Triturus* embryos in Dragonfly


Author: Ilias Kotoulas


The current manual provides a step-by-step guide for the training of Deep Learning models for AI segmentation of µCT-data in Dragonfly. Dragonfly is a versatile software for 3D image analysis, with a user friendly interface for AI applications and 3D image segmentation. The protocol has been developed for the reconstruction of 3D surface models of the external morphology of *Triturus* newts embryos, to be used for morphometric analyses. However this method can be also used or adjusted for other types of data.

#### 1. Loading the data

For this protocol, different embryos CT-scans should be loaded as more data will enable better training . The file format of the dataset used is TIFF files. On the menu toolbar select **File -> Import image files (fig.1)**. On the dialog window that opens select Add, then select the file to be uploaded and press Next **(fig.2)**. In the next dialog window that opens, the pixel size of the TIFF file needs to be provided **(fig. 3)**. Dragonfly in some cases calculates the size of the pixel automatically, however in this particular case the voxel size used is the one given in the µCT-scan files notes. The default voxel size in Dragonfly is in **mm**. If the scan data provide the voxel size in **µm**, then it needs to be converted to **mm**. We repeat the same process to upload all the datasets in the same session. The gray scale of the scan data might differ between the various scans. One way to reduce the problem this creates in AI training and segmentation is to adjust all images in ImageJ software, with automatic adjustment of brightness and contrast.

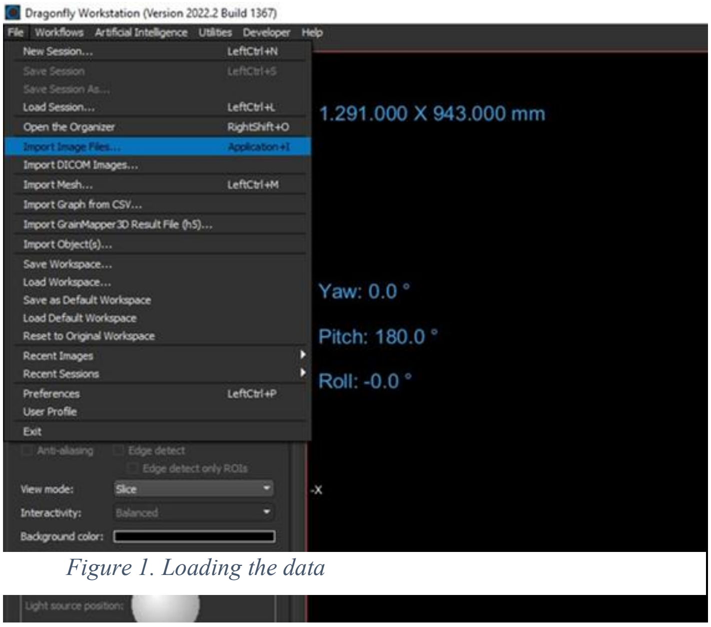


*Figure 1. Loading the data*

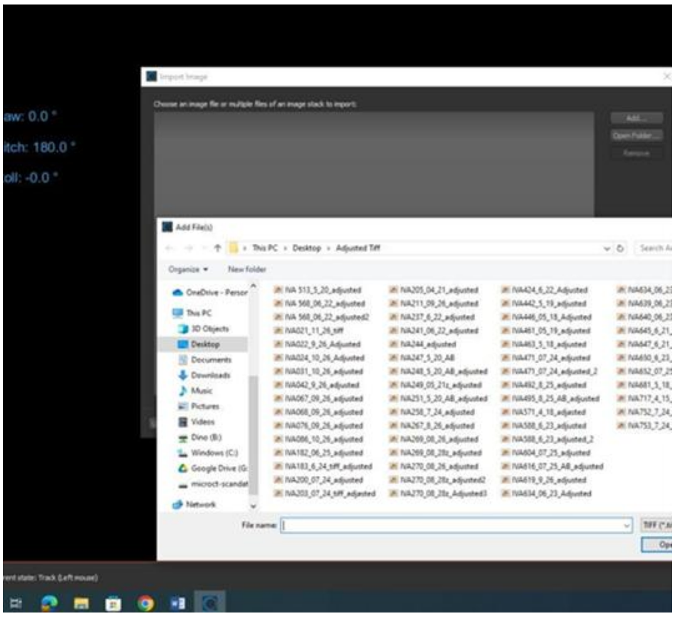


*Figure 2. Dataset selection*

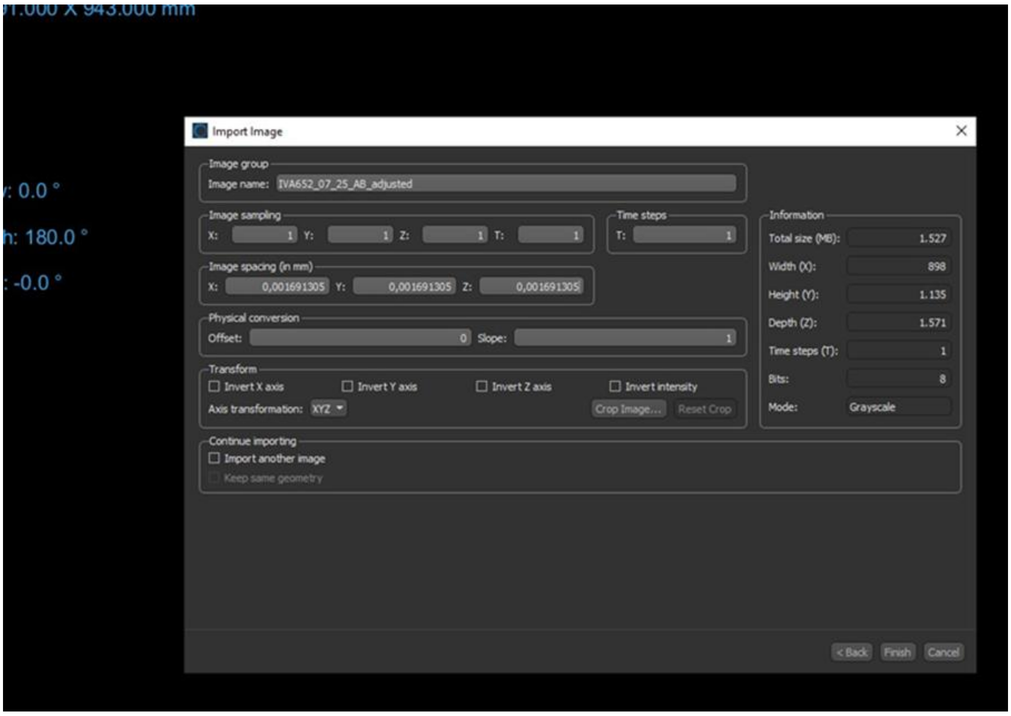


*Figure 3. Conversion of voxel size from µm to mm*

Once the data are loaded, there are many options for 2D and 3D visualization. In the Main window, select different Views in Layout (first row for 2D data and second row for 3D). To see one of the windows only, double click on it and when you double click again you will be back at the multiwindow view. To see volume rendering of 3D data, choose one of the views. Make sure that data are visible and 3D is turned on in Data properties and Settings panel. There are several ways to change volume rendering settings. To change volume rendering to see an object, one of the easy ways is to left click on RANGE in the left corner of the screen and move the mouse **(fig. 4)**.

You can use **Main -> Windows Leveling** to change image levels and use look up tables (LUTs) for both volume rendering and 2D slices. You can also use 3D presets and 3D settings in the Properties panel to further enhance volume renderings **(fig. 4)**

There are many practical shortcuts for working with data in Dragonfly. Here are some examples which could be useful:

1) Change name of data – double click on data name;

2) Browse slices – one option is to right click on “Slice” at the top left part of 2D view and move the mouse; if you want to go to the specific slide, right click on “Slice” and set slice number;

3) Zoom – left+right+mouse wheel click and move the mouse.

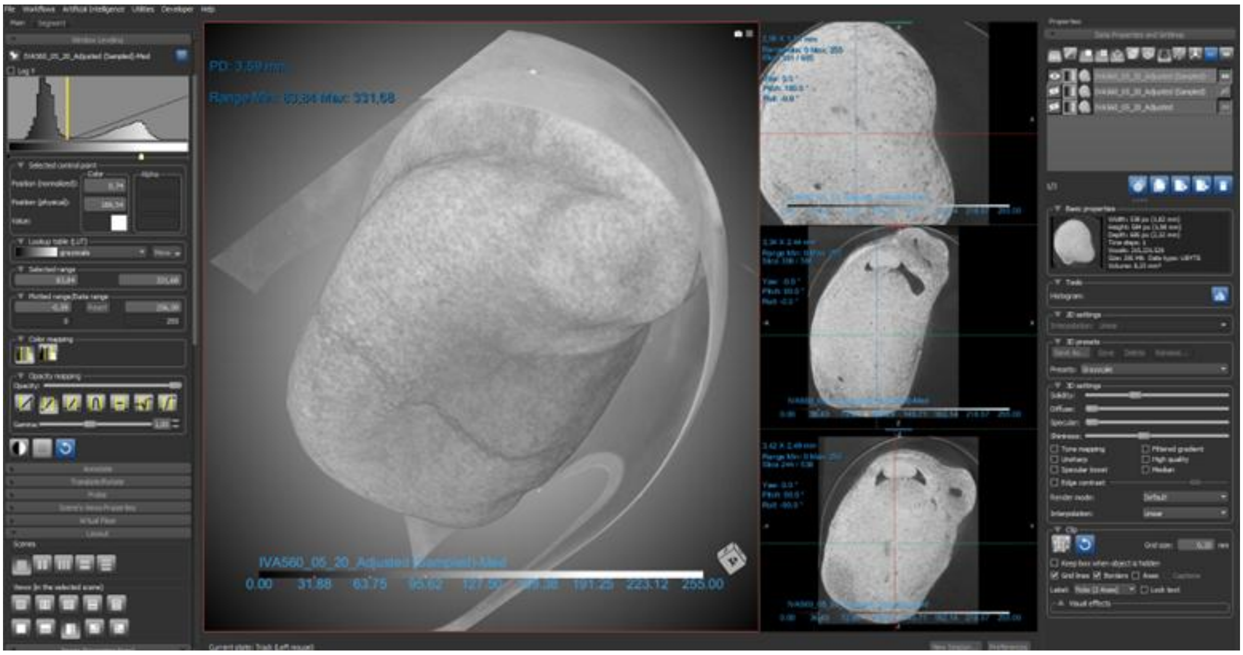


*Figure 4. Window Leveling in the main panel and Layout Views in 2D slices and 3D volume rendering.*

#### 2. Sampling the dataset

Depending on the hardware available, the training of the Deep Learning model and the segmentation process can be quite time-consuming. Several datasets should be loaded, in this example we use data from four individuals. A method to increase the speed of the process is to reduce the data volume. A practical way to do that is by downsampling the image stack files. This process increases the size of pixels and reduces the number of slices proportionally, and therefore the data volume. With this method, the resolution of the image stack is reduced, however, the physical size of the volume remains the same[1]. To sample the model, right click on the uploaded data in the **window Data Properties and Settings -> Modify and Transform -> Sample (fig 5.)**. Select **Downsample by a factor of 2 -> Apply (fig. 6)**. After sampling, new datasets with the sampled data are created, and they are visible in the **Data Properties and Settings** section with the indication (Sampled)* **(fig.7)**. The previous datasets can be removed by selecting them and pressing the garbage bin icon underneath the data. To make a dataset, a segmentation or any data visible in the main screen of Dragonfly, in the Data Properties and Settings window, press the eye symbol of the desired data. Repeat the downsampling process for all loaded datasets.

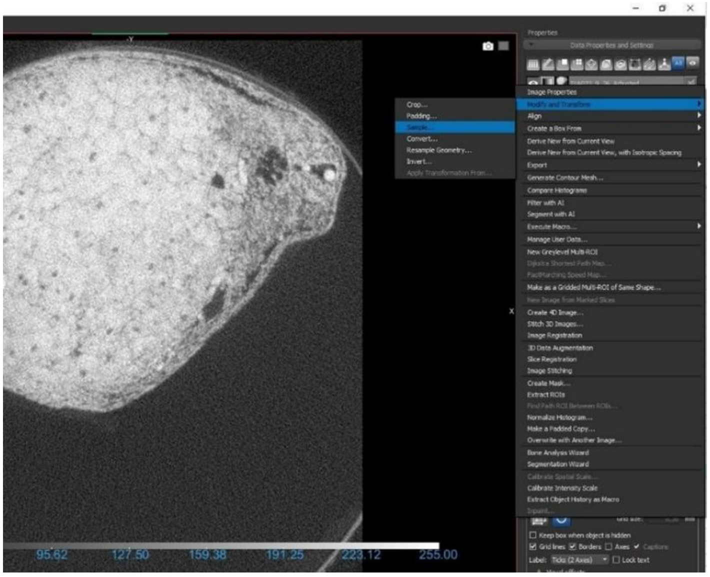


*Figure 5. Sampling the dataset*

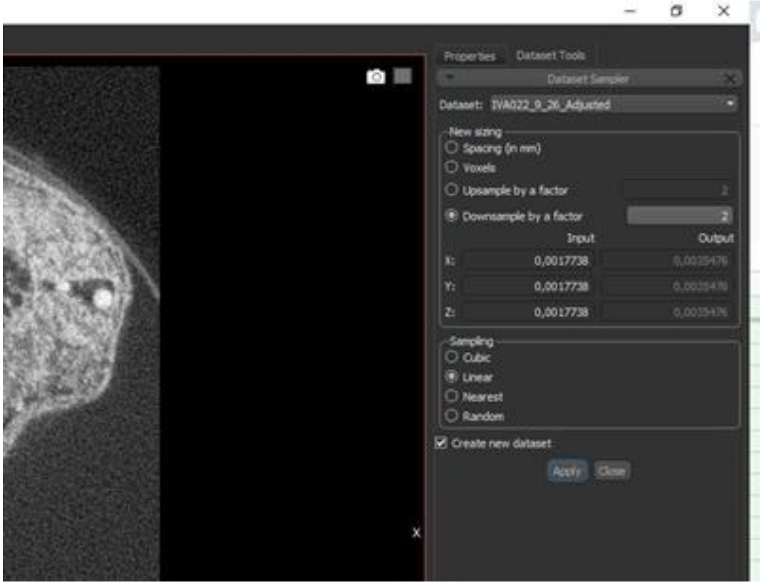


*Figure 6. Sampling parameters*

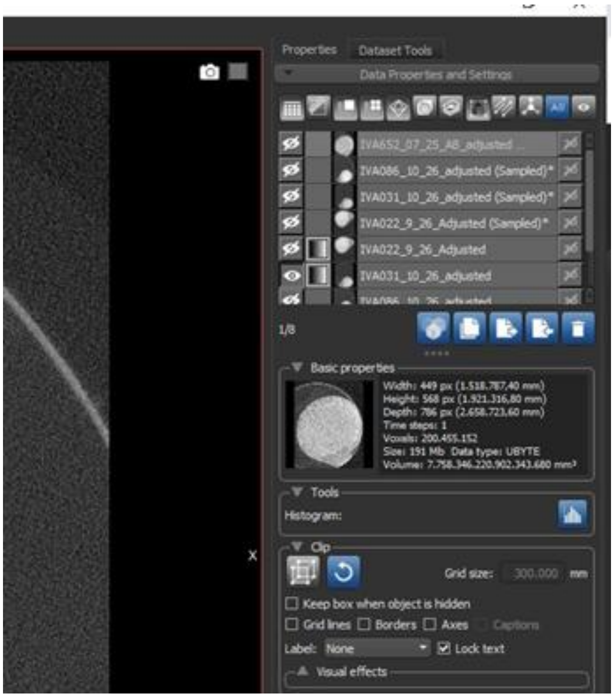


*Figure 7. Sampled datasets*

#### 3. Filtering

In general, filtering the images of the dataset can improve the quality of the segmentation. Before training this particular model, the Median filter was used. The Median filter has some de-noising effect on the data and to a degree, can homogenize pixel intensities between the different data sets. However, excessive use of the Median filter can distort the images and hinder the extraction of morphological information[2]. To open the filtering function on the toolbar on the top, select **Workflows -> Image filtering (fig. 8)**. After selecting Image Filtering, a new window will pop up. On the function panel select **Median** from the list of filters, the Input, which is the desirable dataset, the **3D Dimension** in the options and press **Apply (fig.9)**. Repeat this process for all datasets by changing dataset in Inputs. After the filtering, new datasets will be created with the indication on their name (Sampled)-Med. Close the window and the new datasets should be on the **Data Properties and Settings** section. In this particular example, only one iteration of Median filtering was applied. In general more iterations of filtering can be applied, creating additional datasets by pressing the **Add Operation** icon on the filtering panel **(fig 9.)**. Different combinations of filters can be used by adding operation and selecting a different filter, however that is beyond the aims of this manual.

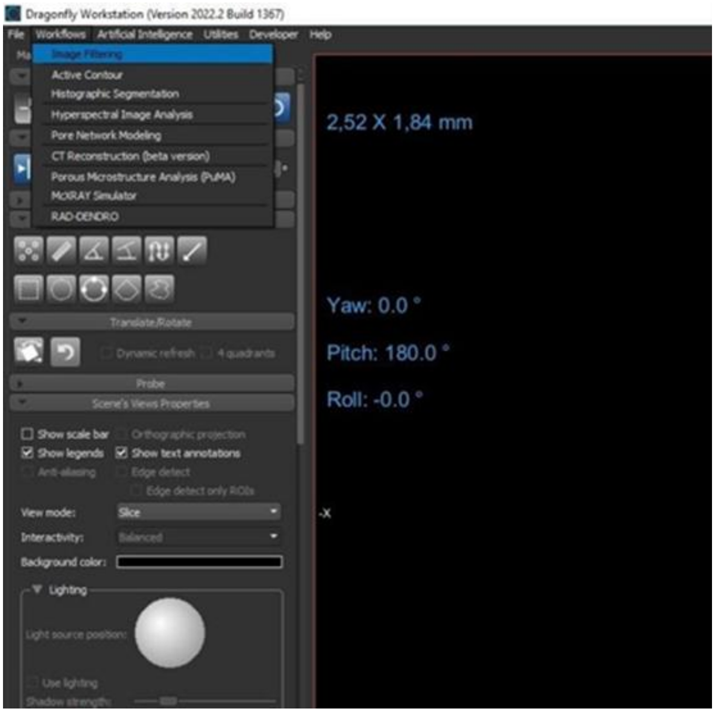


*Figure 8. Image filtering*

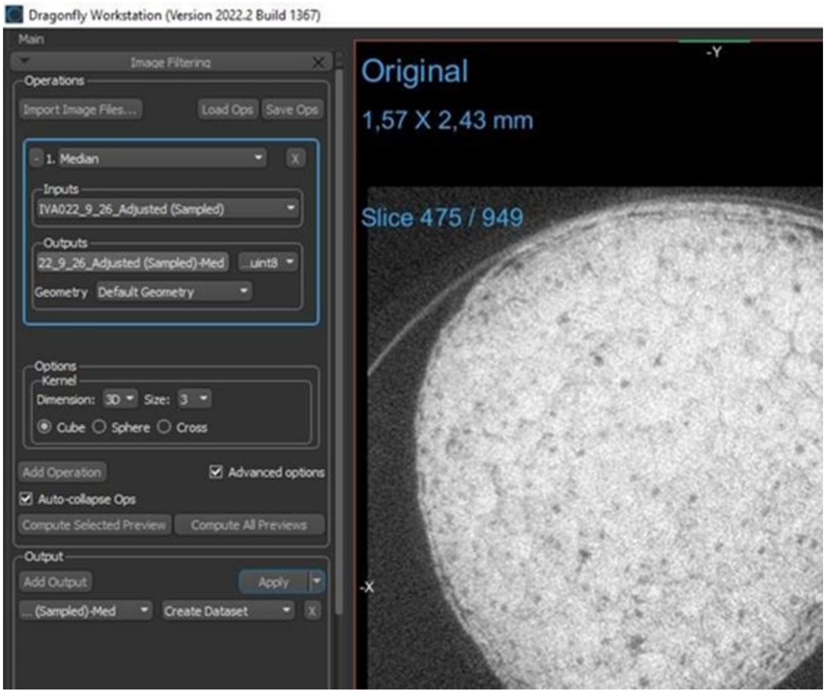


*Figure 9. Filtering parameters*

#### 4. Segmentation Wizard

The Segmentation Wizard function of Dragonfly is a tool that can be used for preparing trainings for 3D models or for creating the training data for Deep Learning and machine learning models. For creating the training data, a number of images of our datasets must be segmented in **ROI’s (Regions Of Interest)**. Segmentation Wizard provides a relatively quick way to create this training data, by identifying automatically different objects of the image using a predefined set of rules[3]. On the menu toolbar, select **Artificial Intelligence ->**

**Segmentation Wizard (fig.10)** and select one of the datasets and press continue **(fig. 11)**. After selecting the dataset, a new window will open for using the Segmentation Wizard.

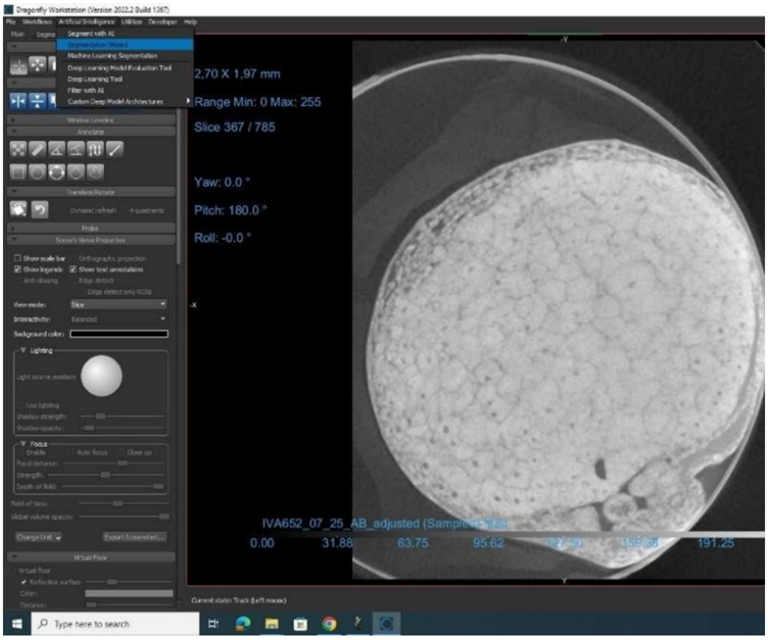


*Figure 10. Segmentation Wizard*

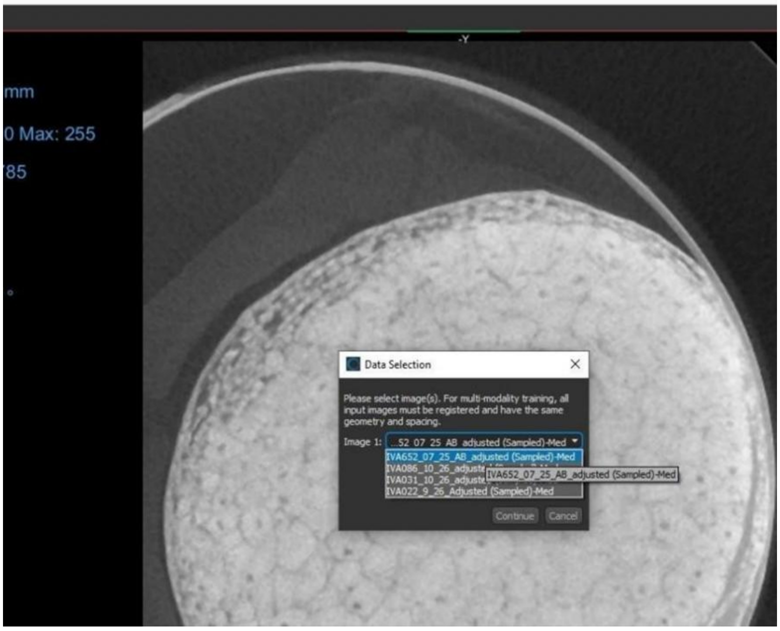


*Figure 11. Segmentation Wizard dataset selection*

For the example used in this manual, 4 slices per dataset were selected, from different regions of the embryos, covering its full length, to capture all the variation of the different tissues. After selecting the first slice on the main screen, on the Input panel press the icon with the + symbol **(fig.12)**. A green frame will appear on the slice in the main screen and Frame 1 will be added in the **Input** data window on the panel.

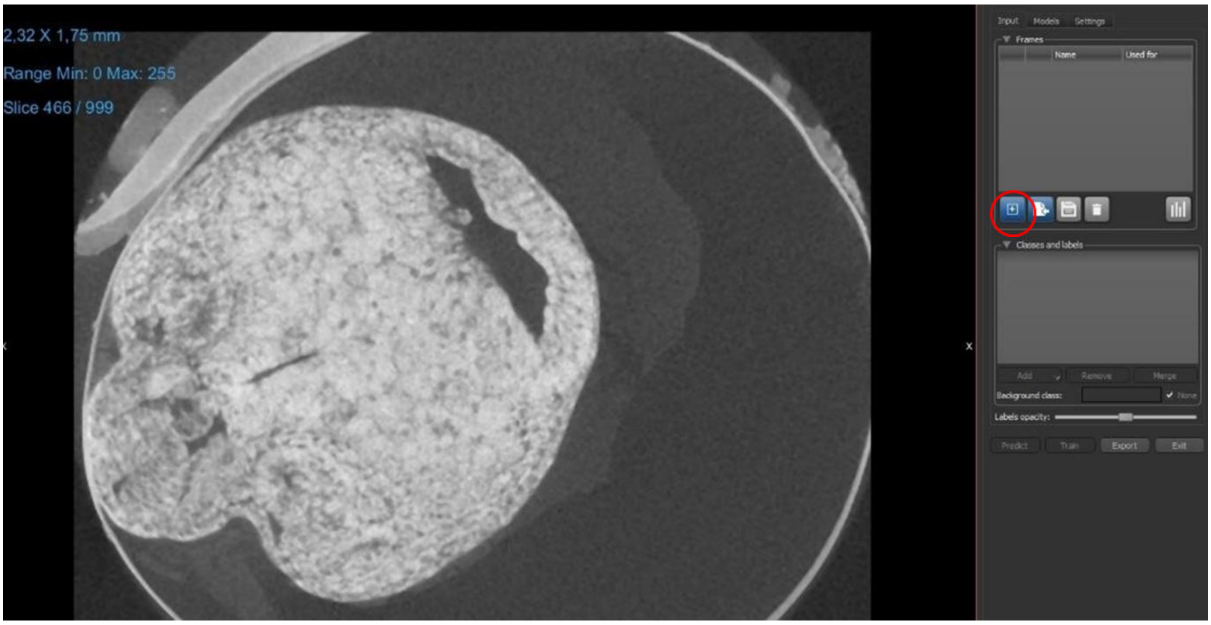


*Figure 12. . Image creation in the Segmentation Wizard (+ sign in red circle)*

For practical reasons, write down the number of slices that you are segmenting, as it will be useful later, and add another slice which can be deleted later, to more easily go back to the one you are working on, if you for example accidently move the mouse wheel. To go between slices, double click on the Frame you wish to work on. Additionally on the **Classes and Labels** window a set of 2 classes will automatically appear. For this example we need 3 classes, so 1 more will be added **(fig. 13)**. The name and the color of each class can be changed, but the order of the labels for each type of class should remain the same for all datasets we are going to use. Therefore the **Membrane** class must remain on **Label 1**, **Embryo** on **Label 2**, Noise on **Label 3**. The next step is to define the **Regions Of Interest (ROI’s)** of the segmentation, which correspond to the classes Membrane, Embryo, and Noise. For that, on the **Main** panel, in the **2D view tools** select the brush tool **(fig. 14**).

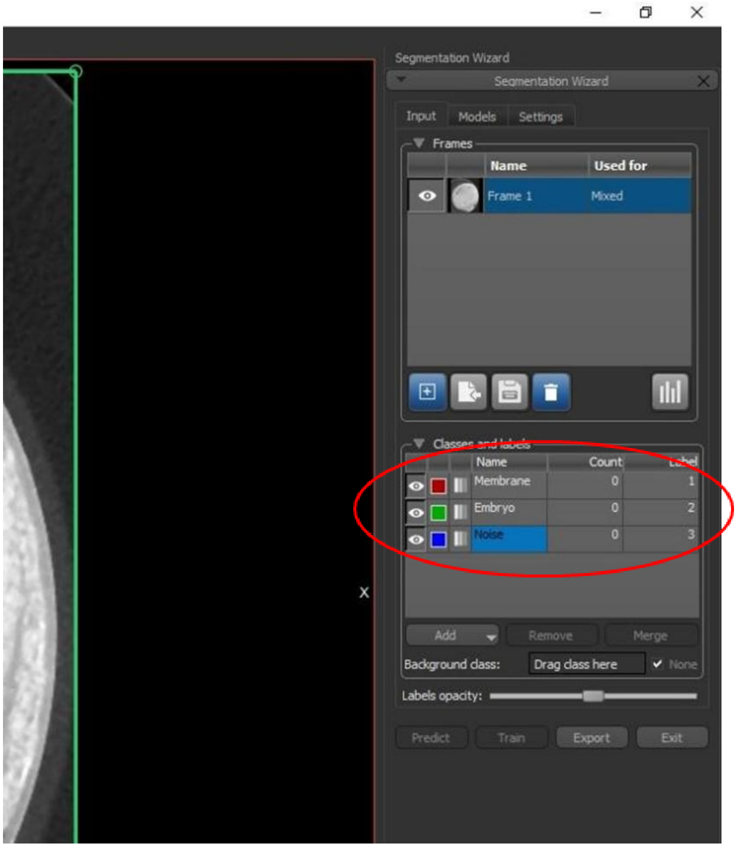


*Figure 13. ROI classes (in red circle)*

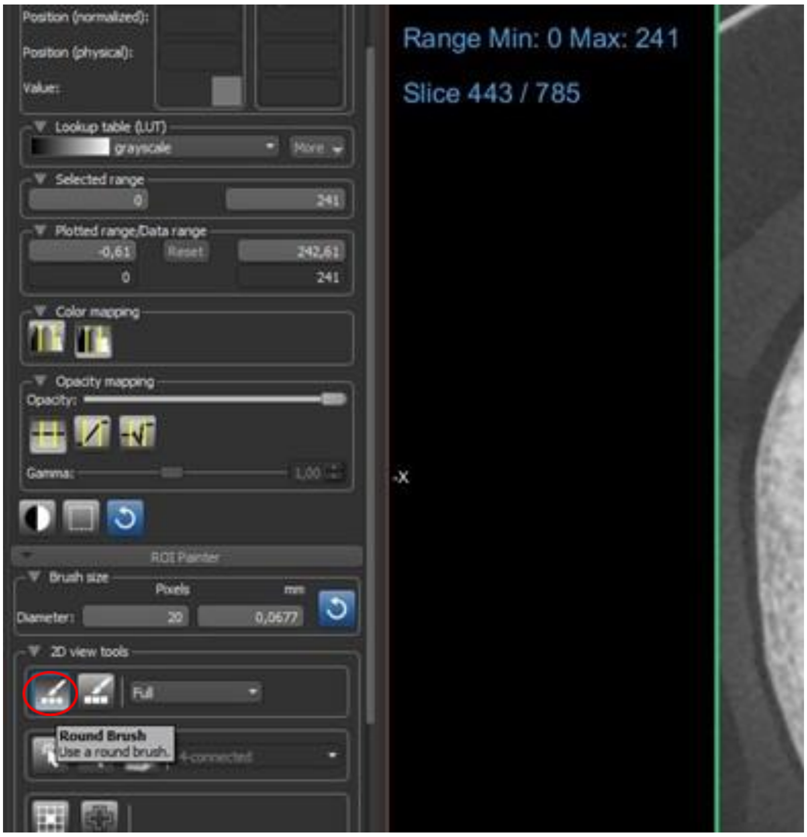


*Figure 14. Using the 2D view tools (in red circle)*

With the brush tool, a small part of each region is painted after selecting the corresponding class. If a region has variation in its structure it is better to include all the variation in the painting. For example, the embryo region in this dataset has variation in terms of pixel intensity between the dorsal and the ventral side. For painting the regions:

- **Ctrl + left mouse click ->** Adding painting material
- **Shift + left mouse click ->** Removing painting material
- **Ctrl or Shift + mouse wheel ->** Increase- decrease the surface of the brush tool
- **Pressed mouse wheel + moving mouse ->** Zoom in – out **Left mouse click + right mouse click ->** Moving object

After painting the regions press the **Train** button **(fig. 15)**.

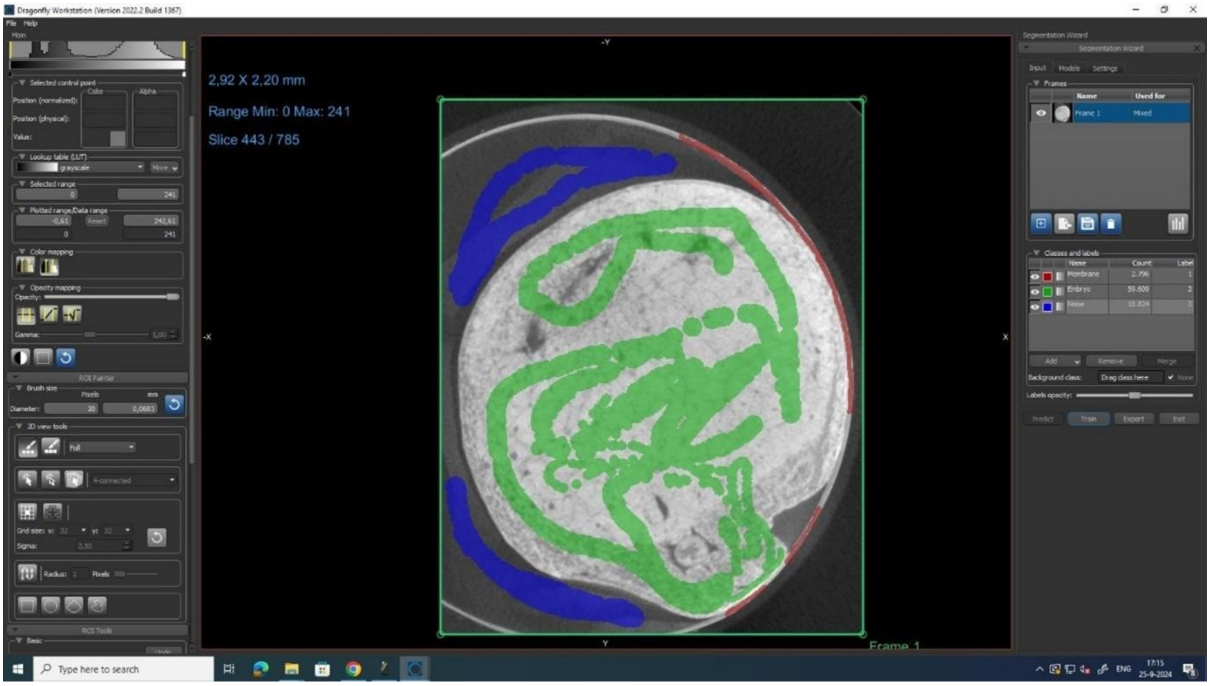


*Figure 15. Data preparation. A small part of each region belonging to different classes is painted*

A dialogue window will open that allows the selection of the type of training **(fig. 16)**. The type of the model in this example is not that important. In this example the segmented slices will only be used for Deep Learning training, not for training in the **Segmentation Wizard**. Press continue after selecting the model. If an additional window pops up during the training, press OK, and the training will continue. After the initial training finishes, double click on the main screen and below the initial coloured slice a fully segmented image will appear **(fig. 17)**. This segmentation is predicted by the colouring that was performed in the initial slice. Press the upwards arrow in the predicted image to process it.

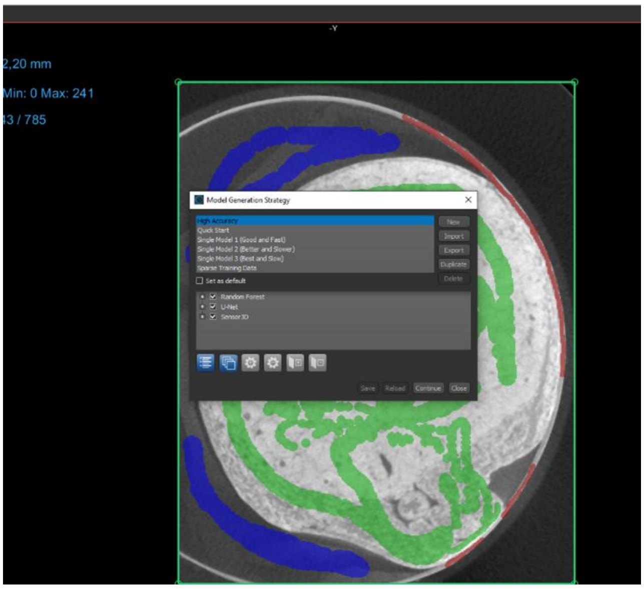


*Figure 16. Training in Segmentation Wizard*

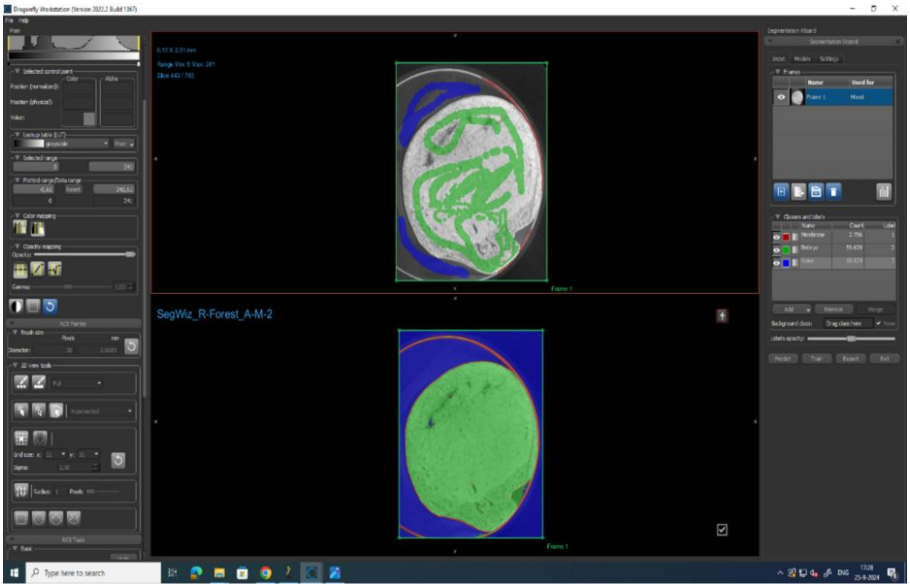


*Figure 17. Adding the predicted image for correction (arrow in red circle)*

In this case it is notable that small parts of the **ROI’s** are miss-recognized and coloured as if belonging to different **ROI**. For example parts of the membrane (red coloured region) are coloured like the embryo’s body (green coloured region) and parts of the embryo are coloured as membrane regions **(fig.18)**. The brush tool can be used to correct the colour and paint each region with its respected colour **(fig. 18)**. If it does not work, try to change class and then it should work. Make the corrections only in 2 of the 3 classes of ROI and then add all the unlabeled voxels to the $3^{rd}$ class (**fig.19**) in order to save time.

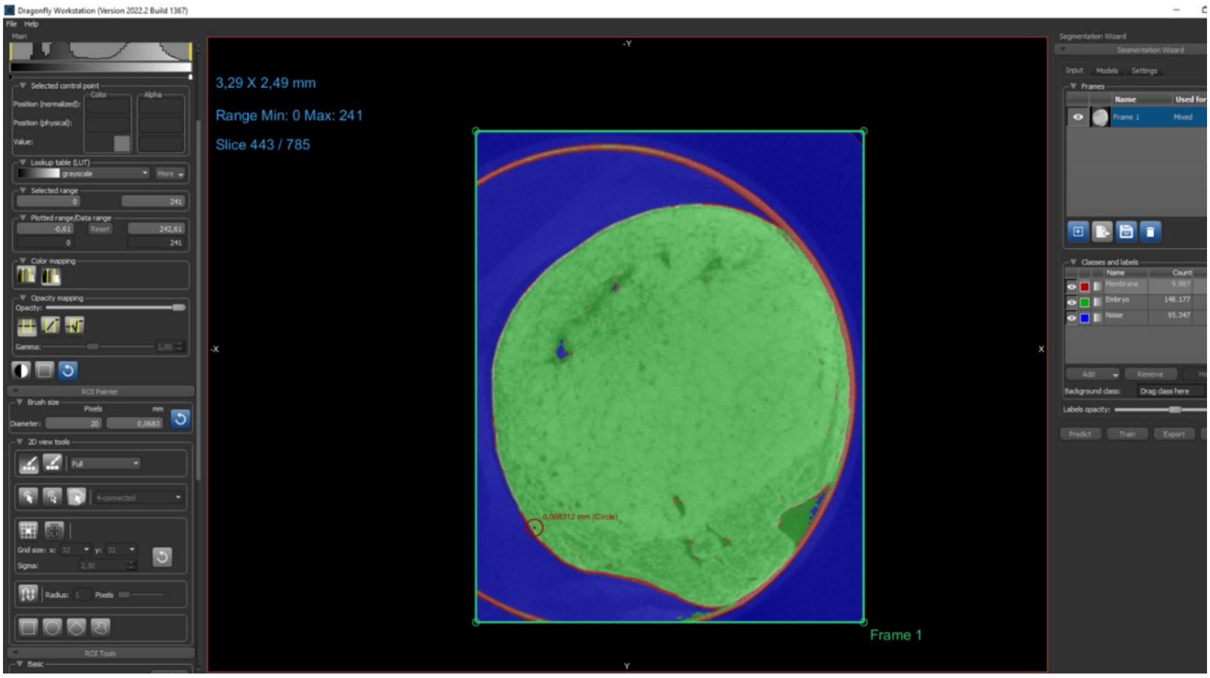


*Figure 18. Image before correction. Small parts of each region are painted as different regions*

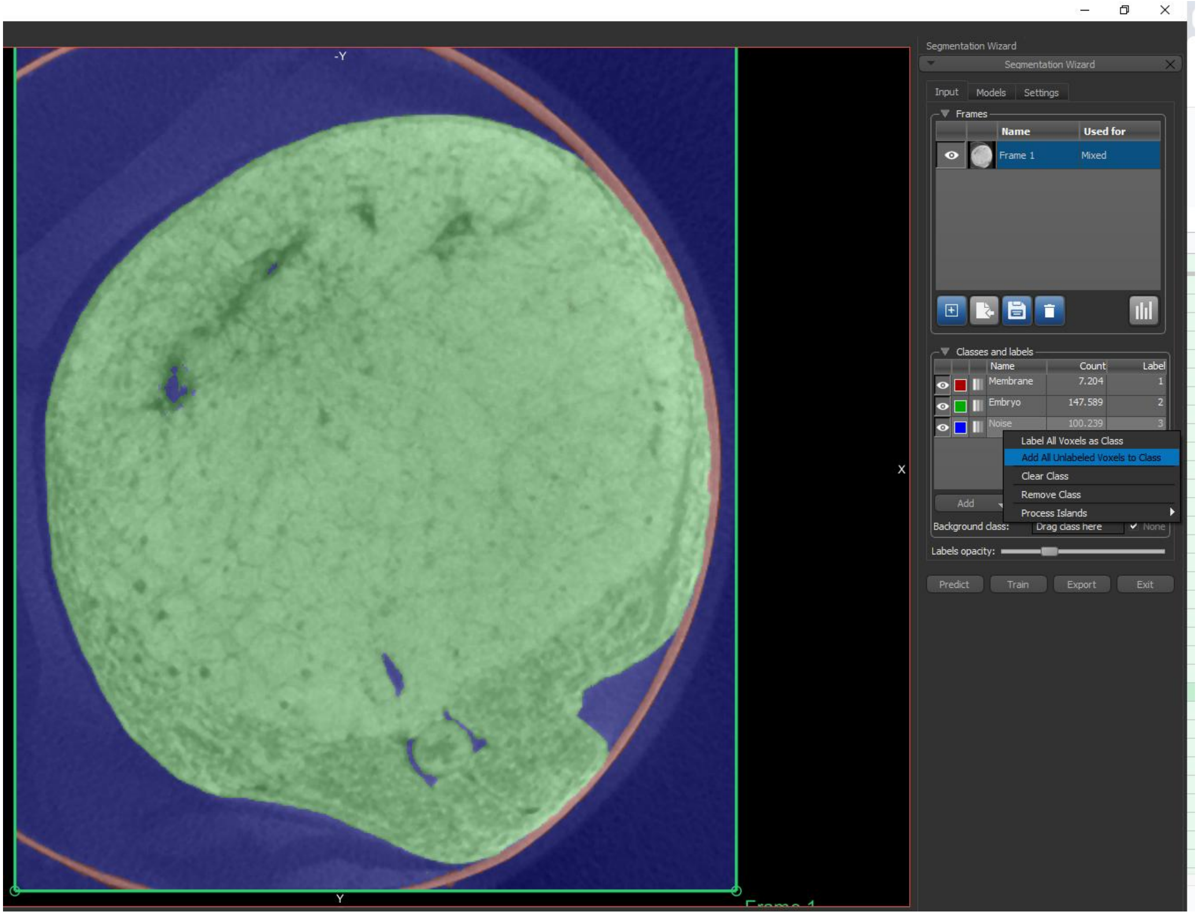


*Figure 19. Manually corrected image after prediction*

After correcting the predicted segmentation, move to a new slice that is going to be included in the training. Make sure that the slice in the main screen is zoomed out and fully visible. Press **Predict** and repeat the process for as many slices in the dataset as necessary for the training. Press double click on the slice and the predicted segmentation will appear on the bottom of the screen. Changes can be made to any of predicted models if two or more options are given. If there is a mistake during the corrections (for example, label all voxels as a class instead of add all unlabelled voxels) , just press the up arrow of the desired predicted model again. In this example of training, only 4 slices per dataset were segmented using the **Segmentation Wizard** tool. The segmented slices should be exported as an multi-ROI by pressing the disk symbol under the Input window of Segmentation Wizard. After completing the process, close the **Segmentation Wizard** window and **exit without publishing**. The segmentation data should be visible in the **Data Properties and Settings** window **(fig. 20)**. The process should be repeated for all available datasets.

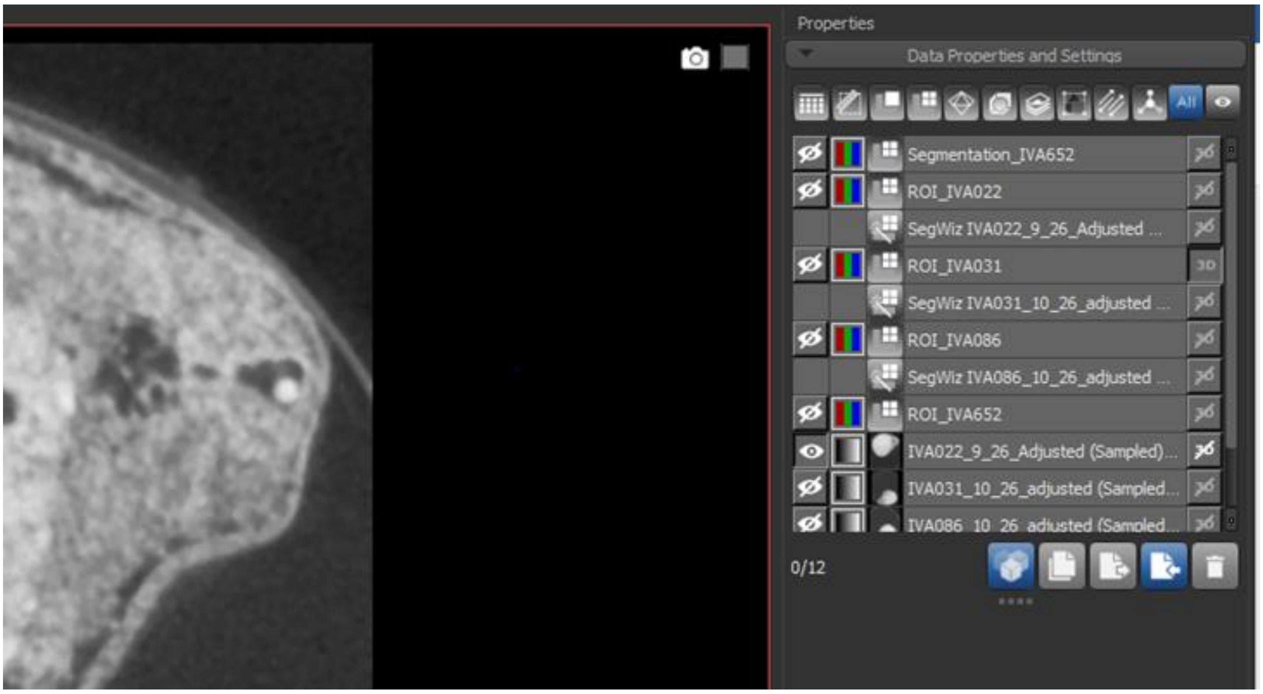


*Figure 20. Segmentation data in Data Properties and Setting*

#### 5. Masking

Masking is a practical way of reducing a dataset, into smaller subsets. For this example the subset necessary for the training of Deep Learning model is the segmented slices produced in the **Segmentation Wizard**. For masking the data, we first need to create a new **Region Of Interest (ROI)**. First select the dataset in the **Data Properties And Settings** and on the **ROI Tools** section in the **Segment** panel select **New**. On the small window that opens, make sure that in the **Geometry** tab the name of the dataset for this mask is selected **(fig. 21)**.

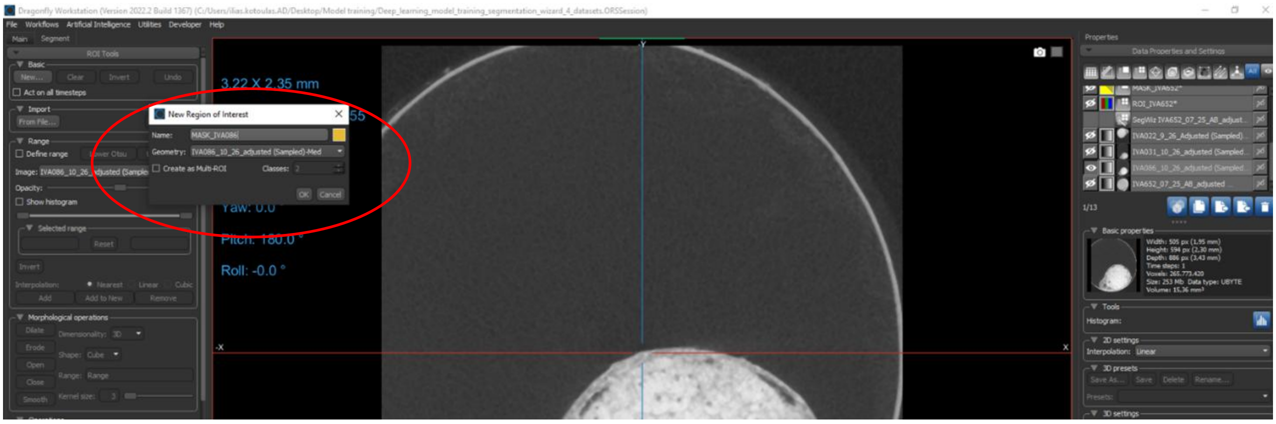


*Figure 21. Creation of mask ROI*

Only one **Class** is necessary for the masking, so no need to select “Create as Multi-ROI”. Press OK and the new **ROI** will be added in the **Data Properties And Settings**. Repeat the process for all the datasets. To mask a segmented image, first make the dataset you are working on visible (if it does not work directly, go to main window and change layout) and find the slice that you have segmented (if you have not written down slice number previously, you can go to segmentation wizard and double click on frames). Select the mask ROI in the **Data Properties And Settings** and in the Segment panel choose **2D view tools** to select the square shape. Marquee select the entire image by pressing **control + right click (fig. 22)**. The masking can be removed by marquee with **shift+right click.** Repeat this process for all segmented slices in all the datasets.

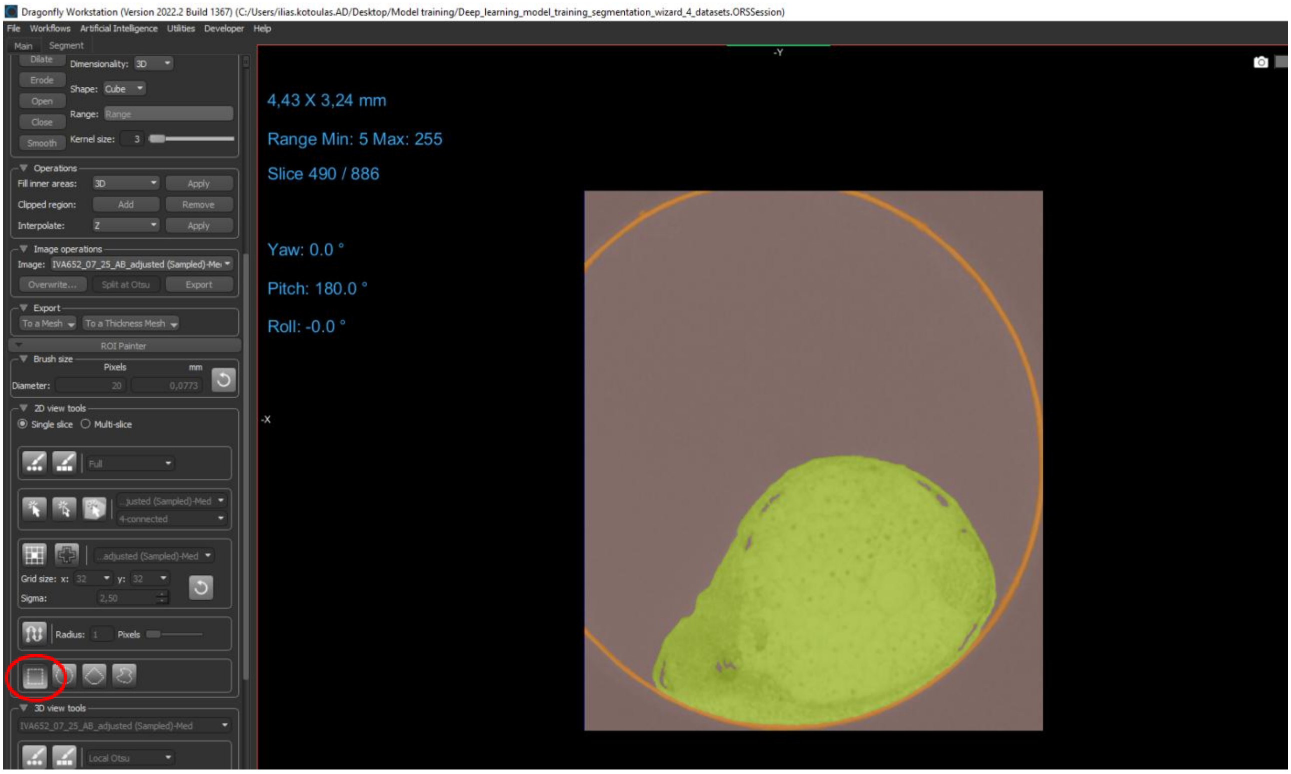


*Figure 22. Data with masking (in red circle the selection of the square selection tool)*

#### 6. Deep Learning model training

With the **Deep Learning Tool**, imaging data are processed with the use of convolutional neural networks (CNNs) (REF). On the menu toolbar select **Artificial Intelligence -> Deep Learning Tool (fig. 23)**. The Deep Learning Tool window will pop-up with a list of all the saved trained models in the software. From the Deep Learning Tool window we can add or remove new models. Press **New** and the Model Generator window will appear **(fig.24)**. In the Model Generator the initial parameters of the training can be set. For this example as Architecture U-Net is selected and as Model type Semantic Segmentation. The **Class Count** is set on 3, as many as the ROI’s of the segmentation, the **Input count** is set to 1, and the **Input dimension** in 2D. The **Depth level** and the **Initial filter count** are parameters that affect the predictive abilities of the training and therefore the quality of the AI segmentation. In general higher values produce better trainings, however, more computational power is necessary. After setting the parameters, press **Generate**. When this process is done, the model will be added to the list of the Deep Learning Tool. Press **Go to Training (fig.25).**

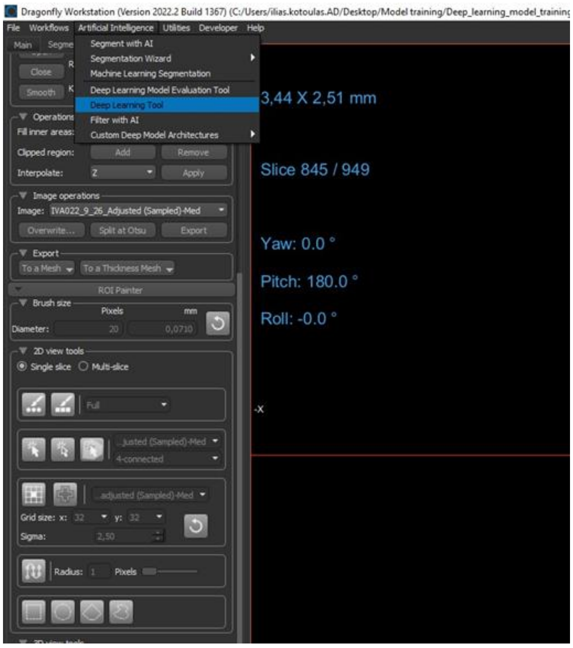


*Figure 23. Deep Learning Tool*

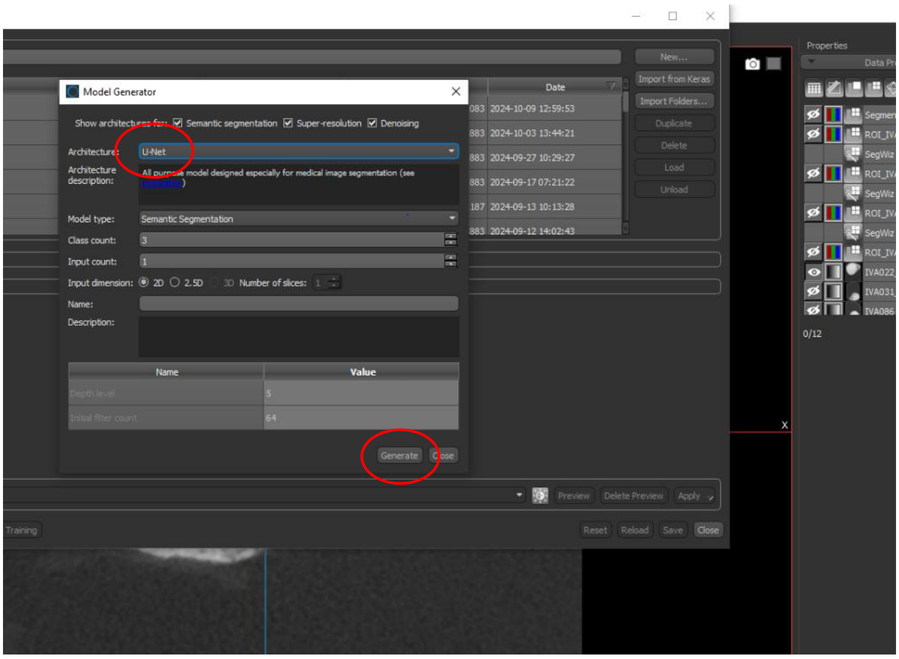


*Figure 24. Setting the parameters in the newly created Deep Learning training*

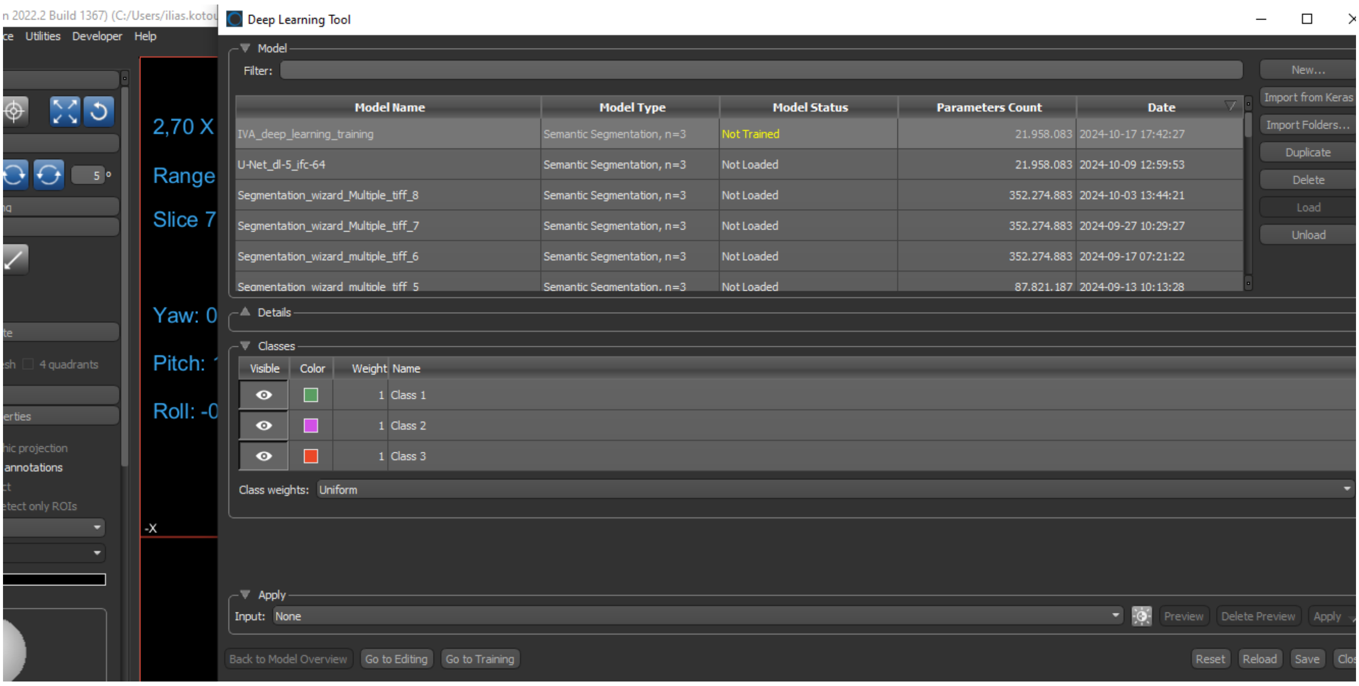


*Figure 25. Training the model*

Load the data in the Training data section of the window by adding the data set with the plus **(+)** sign and select the dataset in the **Input** tab **(fig.26).** After the dataset selection in the **Output** and the **Mask** tab, the ROI and Mask data related to this dataset should appear automatically. Select the next datasets with the **(+)** sign. In this window, various parameters of the training can be adjusted. For example, the data **Augmentation** increases the available amount of data by transformation of our original data. Deep learning neural networks perform better with an increase of available data for training, however, this comes at the cost of additional computational power and time. For this example, all parameters are left at the default settings. In general, the ideal combination of parameters is a matter of experimentation.

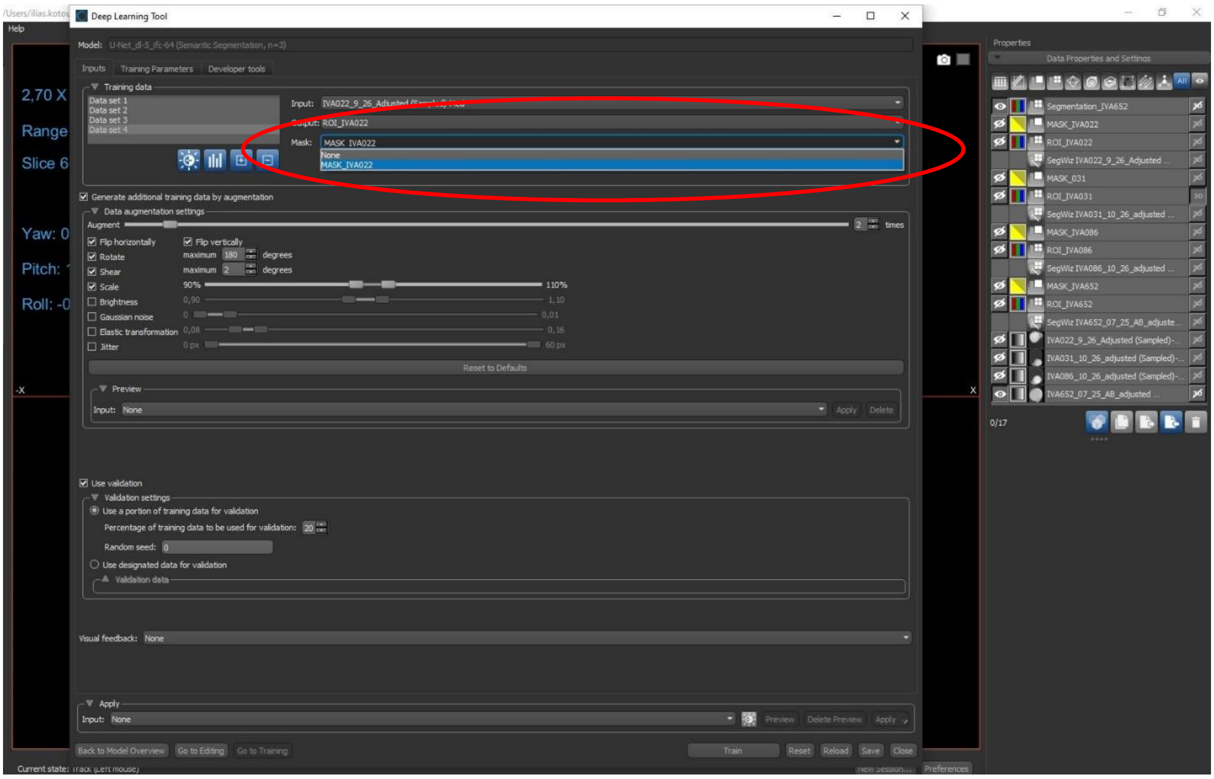


*Figure 26. Adding data for training*

In the **Training Parameters (fig.27)**, additional parameters of the training can be adjusted. Also the **Estimation memory ratio** calculates the memory ratio of the system necessary to train the model. If green, the memory requirements are within the system’s capabilities. If yellow or red, then the memory requirements are close to the system capabilities or exceeding it. After selecting the desired parameters, press **Train** on the bottom right part of the window.

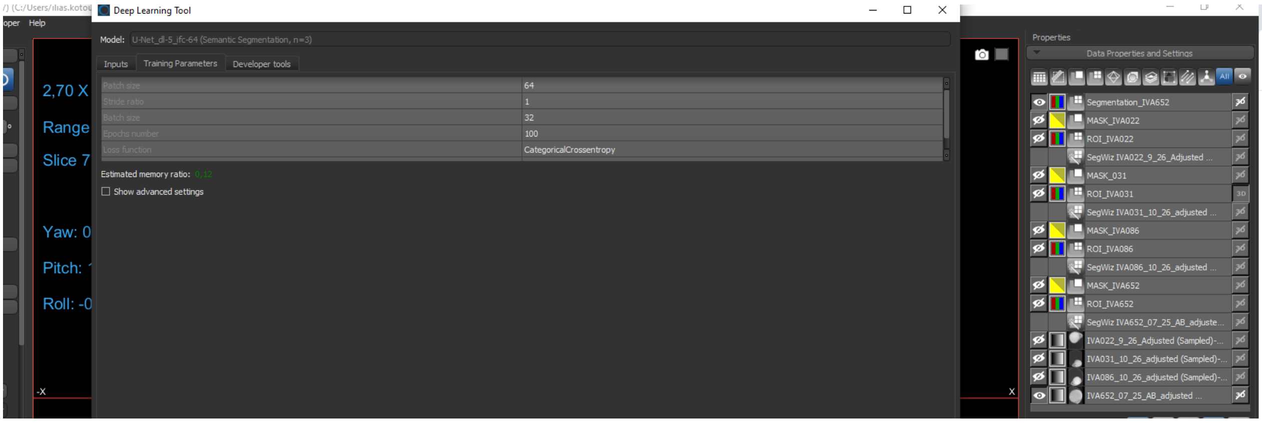


*Figure 27. Setting training parameters*

After pressing **Train**, the progress of the training is visible in the pop-up window. The training will finish when all the epochs will be completed or when there is no value loss after 15 epochs. The value loss parameter can be adjusted in the previous step. After the completion of the training session, press close and then save the model **(fig. 28)**.

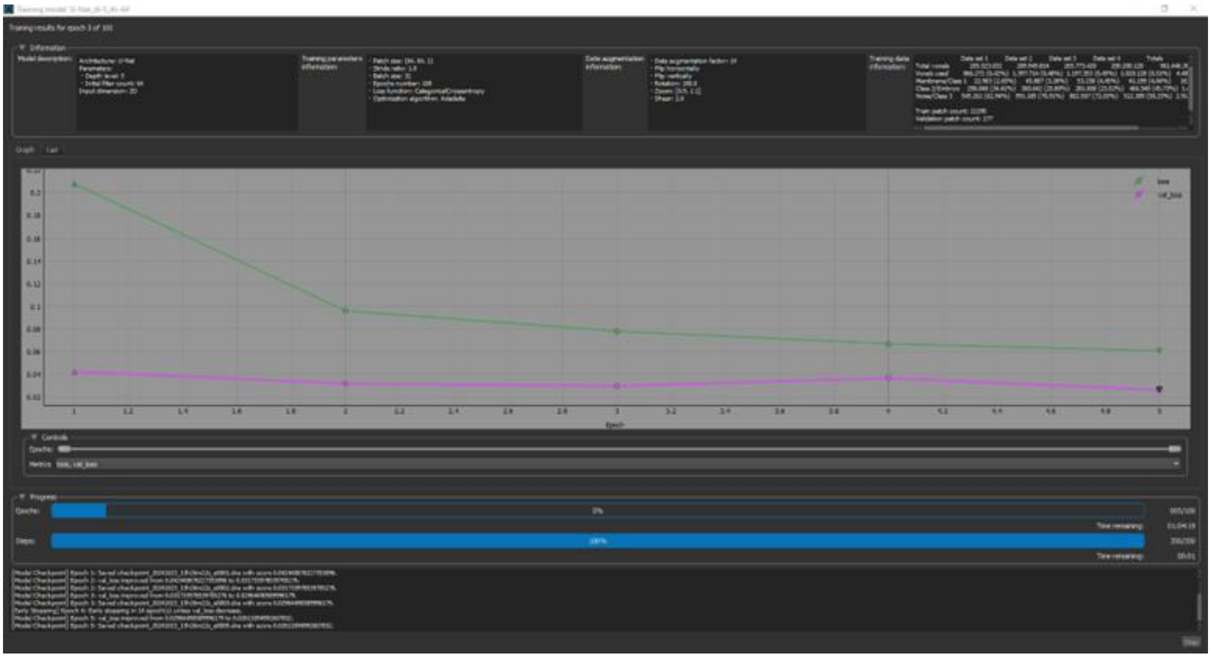


*Figure 28. Training progress window*

For **segmenting with AI**, load a new dataset in a new session. The datasets must be sampled and filtered the same way as described in previous steps. Select the dataset on the **Data Properties and Settings** section and then select the **Segmentation model** in the **Segment** section. Press **Segment** and then select **All Slices (fig. 29).**

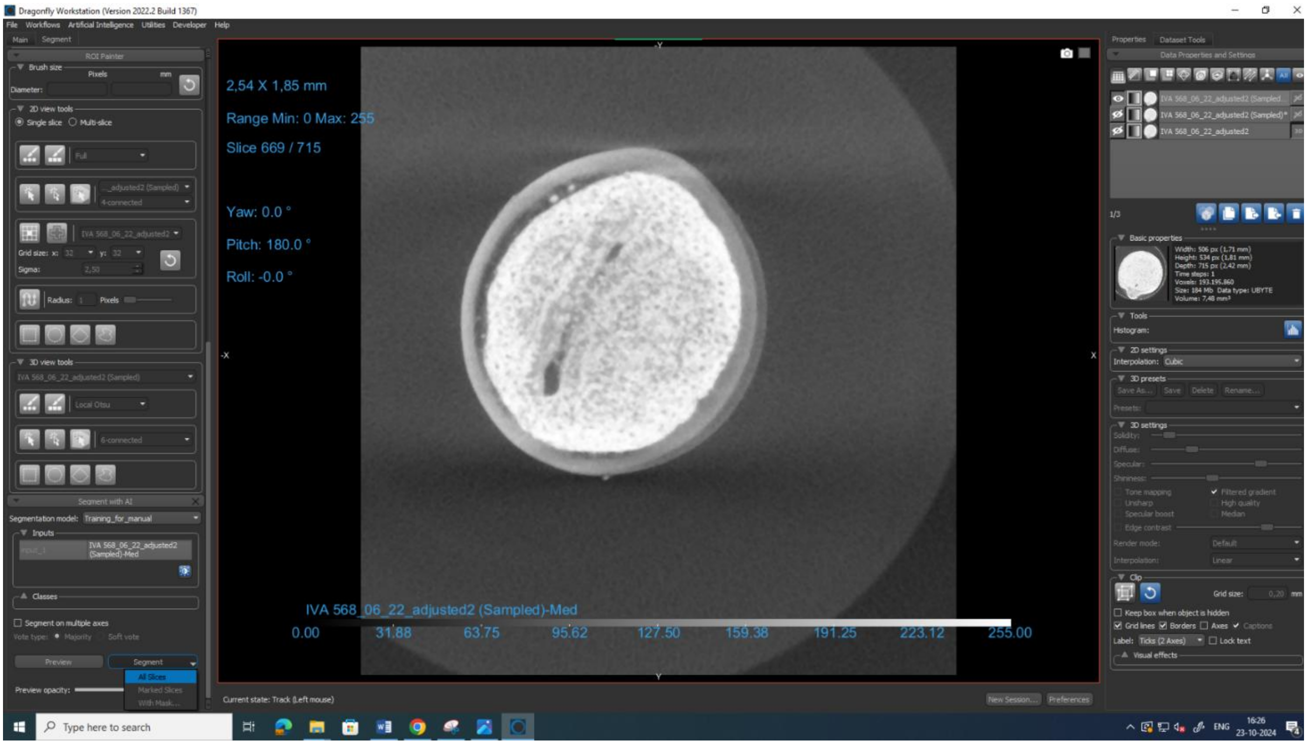


*Figure 29. Segmenting a dataset with AI*

The segmentation data will be displayed in the **Data Properties and Settings** section. The segmentation data can be projected on the original CT-scan data, by pressing the eye symbol next to both of the datasets in the **Data Properties and Settings** section. The class of the segmented embryo should be extracted as a separate ROI, by right clicking on the Embryo class **-> Extract class as an ROI**. The Embryo **ROI** will be added in the **Data Properties and Settings** section **(fig. 30)**. The **ROI** data can be displayed as a 3D model by selecting a view in the **Layout** panel and pressing the 3D button next to the ROI data in the **Data Properties and Settings.** For better visualization, check the **Use lighting** box in the Lighting panel and adjust the **Shadow strength** and the **Shadow opacity**. Typically, after segmenting with AI some corrections need to be made. For example, some parts of the membrane might be segmented with the embryo. Missegmented parts that are not connected to the embryo can be removed quickly by the **ROI** data in the **Data Properties and Settings, right click -> Refine Regions of Interest -> Process Islands -> Keep by largest -> OK**. Some additional corrections might be necessary, like removing small parts of the membrane connected to the embryo, or filling small parts of the embryo that were not segmented. For that the 2D and the 3D view tools can be used for removing or filling manually.

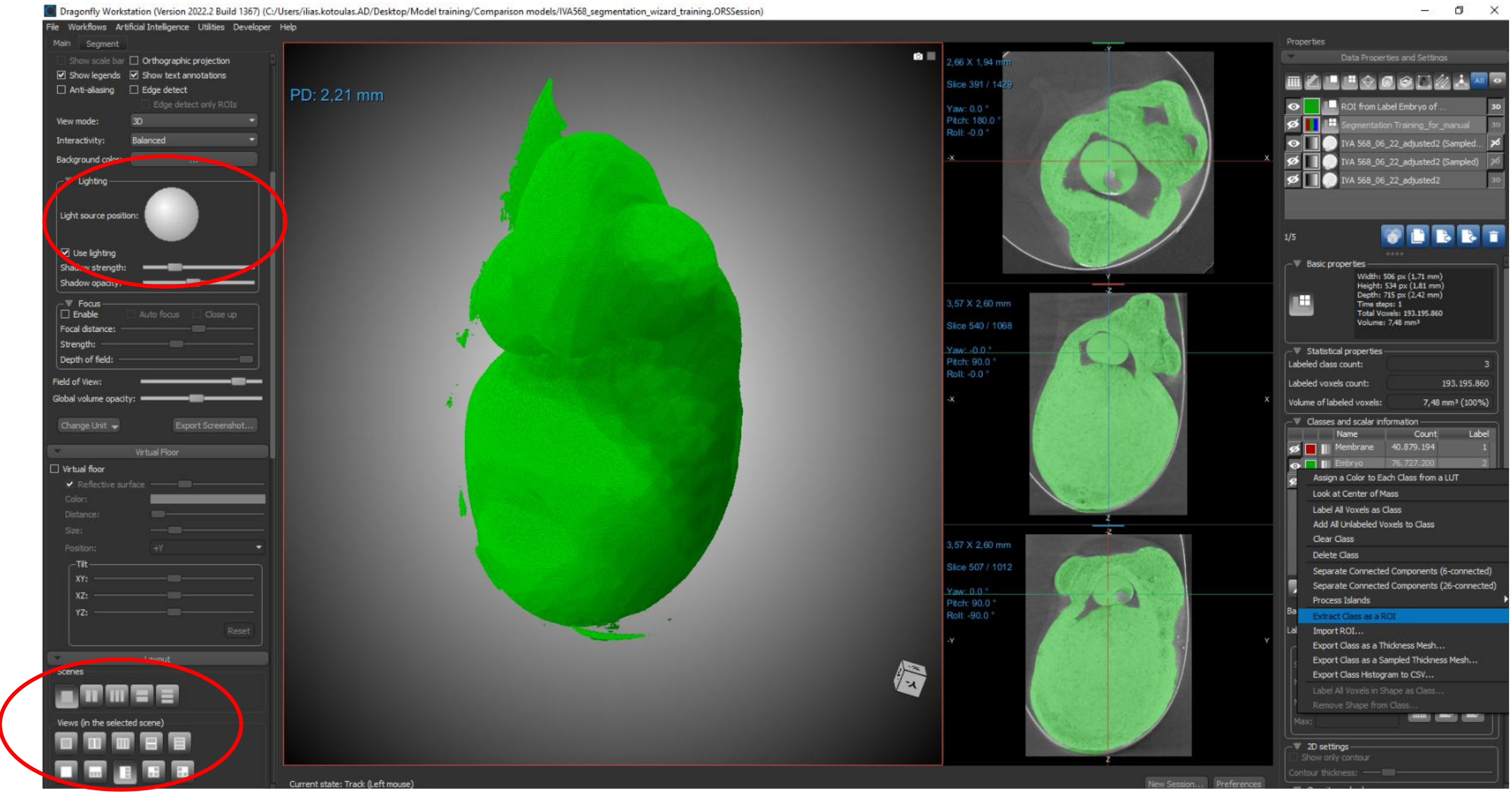


*Figure 30. Complete segmentation. Visualization options within circle*

The embryo **ROI** in the **Data Properties and Settings** can be extracted as a PLY file by **right click on ROI data -> 3D Modeling -> Generate Contour Mesh**. A panel will open in the Dataset Tools where the settings can be adjusted. Set the **Sampling** to 1 and press **Export to Mesh (fig. 31)**. A contour mesh dataset will be added in the **Data Properties and Settings,** which can be visualized in the 3D view screen. The contour mesh can be exported as a PLY file by **right click -> Export -> Mesh to File.**

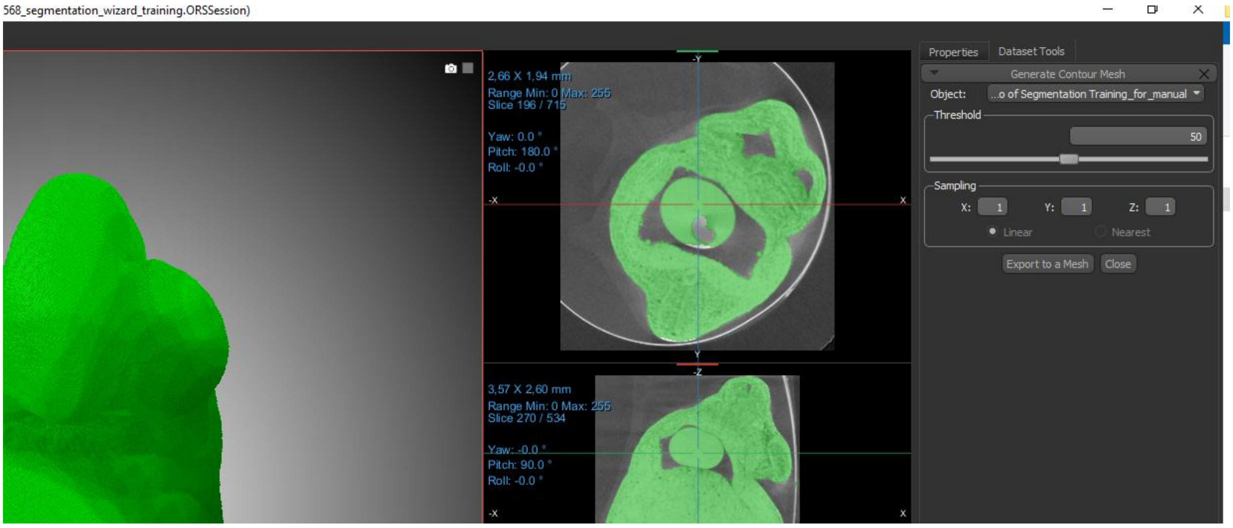


*Figure 31. Contour mesh parameters*

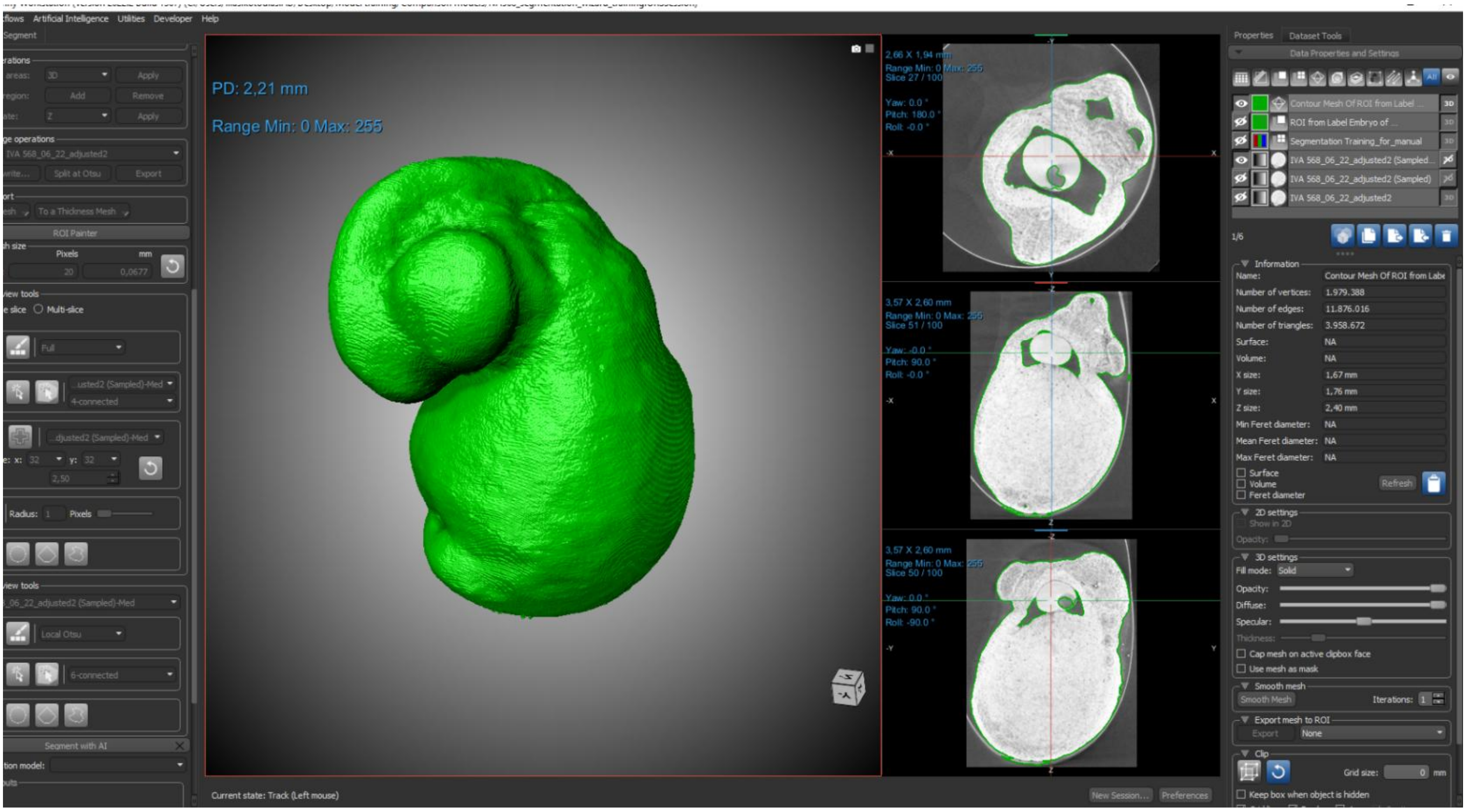


*Figure 32. Contour mesh visualized in the 3D screen*

Literature used:


1. Dragonfly Help, Sampling Datasets.
2. Boles, W. W., Kanefsky, M. & Simaan, M. A reduced edge distortion median filtering algorithm for binary images. *Signal Process.* **21**, 37–47 (1990).
3. Dragonfly Help, Segmentation Wizard.
